# Three copies of one pentapeptide, one disease domain: position distinguishes the copies and burial the deposits in *TGFBI* corneal dystrophy

**DOI:** 10.64898/2026.12.20.775549

**Authors:** Yevheniia Kuznietsova, Konstantin Pervushin

## Abstract

Transforming growth factor β-induced protein contains four fasciclin-1 (FAS1) domains. The pentapeptide ATNGV occurs at structurally equivalent positions in three of them. Across the four aligned five-residue windows, all eight curated dystrophy-associated variants mapped to FAS1-4. We asked which structural features the three copies share and how their contacts with neighbouring domains differ. In both crystal chains, the asparagine in each copy contacted three backbone groups within its own domain, and the invariant glycine adopted a positive *φ* angle. Gln201 and Arg464 contacted the first alanine of ATNGV in FAS1-2 and FAS1-4, respectively. The FAS1-4 ATNGV window was the least accessible of the three in both crystal chains. With all other coordinates fixed, omitting the Arg464 side-chain atoms beyond Cβ restored 44.6% and 49.9% of the ATNGV surface area buried by FAS1-3 in chains A and B, respectively. Reanalysis of published nuclear magnetic resonance assignments revealed backbone amide chemical-shift perturbations at A620–G623 in the FAS1-3/FAS1-4 tandem relative to isolated FAS1-4. The corresponding arginine in periostin contacted the first four residues of TTNGV. Among 44 variants with curated deposit phenotypes, relative solvent accessibility at the wild-type residue was below 0.10 for 25 of 34 variants associated with amyloid deposits and 1 of 10 associated with granular deposits. The association persisted within FAS1-4, after excluding variants in residues 611–633, and after recalculating accessibility for computationally excised domains. Whether the FAS1-3/FAS1-4 contact modulates proteolysis near residues 615–624 and subsequent aggregation remains open.

**Author Summary:** In some inherited eye diseases, protein deposits cloud the cornea, the clear front of the eye. One of the proteins in these deposits, TGFBIp, contains three copies of the same five-amino-acid sequence. All eight disease-associated changes reported in these three copies affected just one of them. What makes that copy different? We compared protein sequences across species and examined how the protein folds. In each copy, one amino acid contacts a distant part of the same domain, and the next adopts an unusual angle. Neighbouring domains partially cover two copies. In the crystal structure, the copy linked to disease was the least exposed to water. Our calculations showed that a single amino acid accounted for nearly half of the area covered by the neighbouring domain in this copy. Measurements in solution also showed that the local environment of this sequence differed between the isolated domain and the domain pair. Across the protein, changes at buried sites were more often associated with a fibrous form of deposit called amyloid. Whether the contact between domains affects how the protein is cut into fragments that can form deposits remains to be tested.

## Introduction

Transforming growth factor β-induced protein (TGFBIp) is a secreted matrix protein containing four fasciclin-1 (FAS1) domains [1]. Mutations in *TGFBI* cause a group of autosomal dominant corneal dystrophies [2] that are classified in part by the appearance of the corneal deposits [3]. In our primary analysis, we used the reported clinical phenotypes to assign variants to two groups, termed *amyloid* and *granular*. The amyloid group included lattice corneal dystrophies. We set aside reports of mixed phenotypes. Most variants we mapped from a curated mutation catalogue [4] fell within the fourth FAS1 (FAS1-4) domain.

*TGFBI* was first identified by cloning a cDNA corresponding to a transcript induced by transforming growth factor β [5]. The crystal structure of a domain pair from *Drosophila* fasciclin I first revealed the FAS1 fold [6]. FAS1 domains occur in bacteria, plants, fungi and animals [7]. In TGFBIp, cell adhesion assays identified NKDIL in FAS1-2 and EPDIM in FAS1-4 as motifs involved in α3β1 integrin-mediated adhesion of human corneal epithelial cells [8]. Binding experiments showed that four FAS1 domains and the RGD motif act cooperatively in binding αvβ3 integrin [9]. In FAS1-4, the pentapeptide ATNGV immediately follows EPDIM within the amyloidogenic segment. ATNGV also occurs at structurally equivalent positions in FAS1-1 and FAS1-2, and it is present in the paralogue periostin. Of the three ATNGV copies in TGFBIp, only one harbours reported dystrophy-associated substitutions. How does its structural environment differ from that of the other two?

Mechanistic studies have focused on how dystrophy-associated variants affect the stability and aggregation of FAS1-4. In the isolated domain, R555W, which is associated with granular corneal dystrophy, increased stability, and the lattice-associated variant A546T decreased it [10]. The A546T variant formed fibrils through multiple pathways *in vitro* [11]. R555W also stabilised the local structure and reduced susceptibility to proteolysis [12]. The serine protease high-temperature requirement protein A1 (HtrA1) cleaved several lattice-associated FAS1-4 variants *in vitro*, promoting fibril formation [13]. Mutation-induced dimerisation has also been proposed as a route to TGFBIp aggregation in granular corneal dystrophy [14]. A broader survey implicated changes in the stability or solubility of FAS1-4, a latent amyloid-forming domain [15]. The biochemical mechanisms of TGFBIp aggregation have been reviewed elsewhere [16].

The crystal structure of full-length TGFBIp revealed an interface between FAS1-3 and FAS1-4 [17]. In that structure, FAS1-3 partially shields the segment of FAS1-4 containing ATNGV. Much of the biophysical work described above used isolated FAS1-4, a construct that lacks this interdomain contact. In human TGFBIp and periostin, only FAS1-4 lacks cysteine residues. It can therefore be excised without disrupting a disulphide bond. This comparison raises the question of how much the FAS1-3 contact reduces solvent accessibility in the motif-bearing segment.

Two structural studies examined fibrils formed from different TGFBIp constructs. Low et al. used cryo-electron microscopy (cryo-EM) and solid-state nuclear magnetic resonance (NMR) to model fibrils formed by the G623R peptide (residues 611–633). Their fibril model included all 23 residues, including the altered motif ATNRV [18]. Jiang et al. determined the cryo-EM structure of fibrils grown from a recombinant V624M construct spanning residues 503–657. The ordered fibril core comprised residues 569–609 and ended before the motif [19]. Both structures describe fibrils assembled from TGFBIp fragments. Proteolysis can generate amyloidogenic fragments of FAS1-4 [13].

We first compared the local geometry and interdomain contacts of the three ATNGV copies in TGFBIp and examined the corresponding sites in periostin, encoded by *POSTN* [20]. We calculated solvent accessibility across residues 615–624 in the intact chain, in FAS1-4 alone and in the FAS1-3/FAS1-4 pair using the same coordinates. We compared the crystallographic interface with published NMR assignments for the FAS1-3/FAS1-4 tandem and isolated FAS1-4. Our primary analysis tested whether solvent accessibility at the substituted position in the wild-type structure was associated with amyloid or granular deposits among 44 variants with curated phenotypes. In separate analyses, we tested whether the association persisted within FAS1-4, after excluding variants in the amyloidogenic segment (residues 611–633), and when accessibility was recalculated for excised domains. We also assessed sequence conservation and predicted solubility, stability and pathogenicity as correlates of deposit type.

## Results

### Dystrophy-associated variants cluster in FAS1-4

Of the 56 missense variants that we mapped from the curated catalogue [4], 45 fell within FAS1-4 and 11 elsewhere. The catalogue classified 54 of the 56 variants as pathogenic or likely pathogenic. Among distinct Leiden Open Variation Database (LOVD) missense substitutions absent from the curated catalogue, 27, 23, 23 and 25 mapped to FAS1-1 through FAS1-4, respectively, and two mapped to the N-terminal cysteine-rich domain (CROPT), previously annotated as an EMI domain [17]. Eleven additional substitutions fell outside these domain ranges.

Using the FAS1 domain alignment, we mapped the FAS1-4 window (residues 620–624) to residues 224–228 in FAS1-1, 359–363 in FAS1-2 and 486–490 in FAS1-3 (Fig 1a). The windows in FAS1-1, FAS1-2 and FAS1-4 contain ATNGV. The equivalent window in FAS1-3 contains GRYGT. Human periostin contains ATNGV in FAS1-1, TNNGV in FAS1-2 and TTNGV in FAS1-4. Within the four structurally corresponding windows in TGFBIp, all eight curated dystrophy-associated variants occurred in FAS1-4 (Fig 1b). Among distinct missense substitutions reachable by a single-nucleotide change, 6 of 28, 9 of 28, 10 of 27 and 6 of 30 had a positive allele count in the Genome Aggregation Database (gnomAD) v4 in the FAS1-1 through FAS1-4 windows, respectively (Pearson’s χ² = 2.90, 3 d.f., *p* = 0.41).

**Fig 1.**
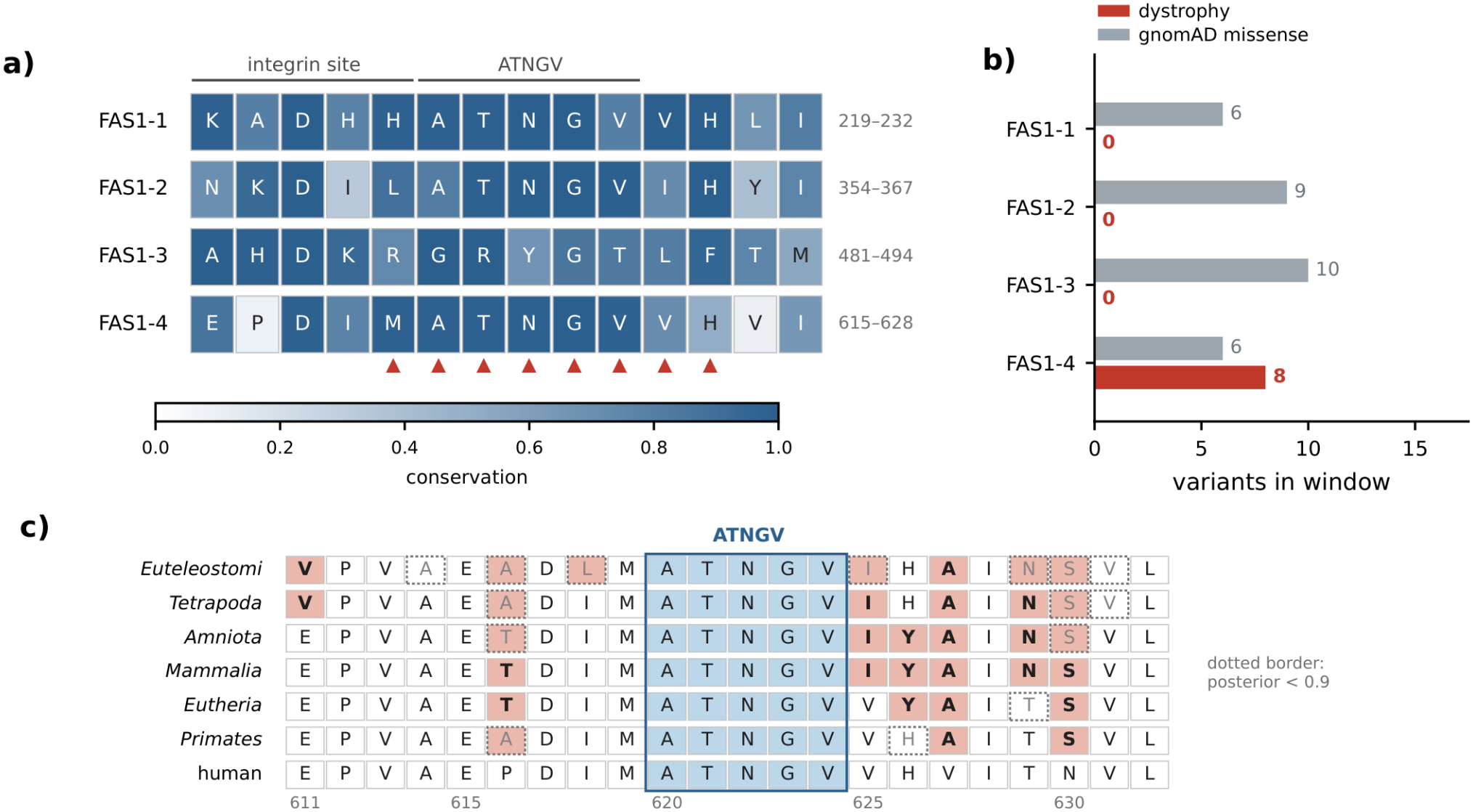
Conservation and variation at aligned FAS1 motif windows in TGFBIp. (a) Aligned 14-residue segments from the four FAS1 domains. Blue shading indicates per-site identity to the human reference across 126 aligned sequences. Horizontal bars mark the columns containing the integrin-binding motifs in FAS1-2 and FAS1-4 [8] and the ATNGV motif. Red triangles mark reported dystrophy-associated substitution sites at residues 619–626 [4]. (b) Counts of curated dystrophy-associated substitutions [4] (red) and distinct gnomAD v4 missense substitutions with a positive allele count (grey) in the five-residue windows aligned to FAS1-4 residues 620–624. (c) Ancestral reconstructions at six nodes for human TGFBIp residues 611–632, with the human sequence shown for reference. Blue marks ATNGV, salmon shading marks differences from the human sequence, and dotted borders indicate marginal posterior probabilities below 0.90.

All six reconstructed ancestral FAS1-4 sequences, from Euteleostomi to Primates, contained ATNGV at the positions corresponding to residues 620–624 in human TGFBIp. At each node, the marginal posterior probability was 1.000 to three decimal places for each of the motif residues. Across the 22-residue segment corresponding to human residues 611–632, the reconstructed euteleostome and primate sequences differed from human TGFBIp at seven and three positions, respectively (Fig 1c). The highest marginal posterior probability for proline at position 616 was 0.0049 across the six nodes.

### The three ATNGV copies share intradomain contacts and backbone geometry

Across 126 aligned *TGFBI* sequences, including the human reference, mean per-site identity to the corresponding human window was 0.952 for FAS1-1, 0.957 for FAS1-2 and 0.986 for FAS1-4. The corresponding value for the GRYGT window in FAS1-3 was 0.867.

The motif glycine was invariant at the corresponding position in all three ATNGV windows. The preceding asparagine was invariant in FAS1-1 and FAS1-2 and occurred in 124 of 126 sequences in FAS1-4. In both chains of Protein Data Bank (PDB) entry 5NV6 [17], the three motif glycines occupied a positive-*φ* region of the Ramachandran plot related by reflection to the conventionally extended β region. The (*φ*, *ψ*) angles in chains A and B, respectively, were (+164°, −157°) and (+164°, −158°) for G227, (+166°, −161°) in both chains for G362, and (+169°, −162°) and (+176°, −162°) for G623. At the equivalent position in FAS1-3, G489 occupied the conventionally extended β region, with angles of (−130°, +152°) and (−131°, +156°).

In both chains of 5NV6, the asparagine side chain in each ATNGV copy contacted three backbone groups within the same domain, 89–120 residues earlier in the sequence (Supplementary Table S8). In FAS1-4, the side-chain oxygen of Asn622 lay 2.92 Å from the backbone nitrogen of Val505 in chain A. Its side-chain nitrogen lay 3.04 and 2.87 Å from the carbonyl oxygens of Leu531 and Arg533, respectively. Asn226 and Asn361 made corresponding contacts in FAS1-1 and FAS1-2. The aligned residue in FAS1-3 is Tyr488.

Of the 1,180 residues with both backbone angles defined across the two chains, seven had *φ* > +140° and *ψ* < −120°. All seven were glycine, including the three motif glycines in each chain. Within 25° in both angles of each chain A motif glycine, all 9–11 residues per neighbourhood were glycine. The corresponding neighbourhoods centred on the reflected points (−*φ*, −*ψ*) contained 13–17 residues each and no glycine. Across the wider FAS1 family, glycine occupied the equivalent position in 151 of 194 domains (77.8%) and occurred in eight of the nine surveyed groups (Supplementary Table S4).

### Neighbouring domains contact two of the three ATNGV copies

Among the four FAS1 domains in 5NV6, only adjacent pairs buried solvent-accessible surface in the pairwise analysis (Supplementary Table S1). In both chains of 5NV6, excision of FAS1-1 left the relative solvent accessibility (RSA) of its motif window unchanged. The FAS1-4 window had the lowest RSA of the four windows in both intact chains (Supplementary Table S3). Assembly reduced window RSA more in FAS1-2 than in FAS1-4 (0.072 versus 0.060 in chain A and 0.069 versus 0.065 in chain B). The GRYGT window in FAS1-3 showed the largest decrease (0.097 and 0.110).

In 5NV6, Gln201 in FAS1-1 and Arg464 in FAS1-3 contacted the backbone carbonyls of Ala359 in FAS1-2 and Ala620 in FAS1-4, respectively. The Gln201 Nε2–Ala359 O distance was 2.78 Å in both chains. The two terminal nitrogen atoms of Arg464 lay 2.79 and 3.19 Å from Ala620 O in chain A and 2.78 and 3.15 Å in chain B. In both chains, the first four residues of each of these two ATNGV copies lay within 5 Å of the corresponding Gln or Arg residue. The terminal valine lay outside this range. In the alignment, 89 of 126 sequences had glutamine at the position corresponding to Gln201. All 125 sequences with a residue aligned to Arg464 had arginine, and one sequence had a gap. None of the 56 curated variants [4] affected Arg464.

### Arg464 contributes to shielding of ATNGV in FAS1-4

In chain A, for FAS1-4 residues 615–624, which encompass EPDIM and ATNGV, area-weighted RSA decreased from 0.238 in the domain excised from 5NV6 to 0.148 in the complete chain. The FAS1-3/FAS1-4 pair reproduced the full-chain accessibility values at all ten positions to three decimal places. FAS1-3 accounted for the entire decrease within this segment and for 73.4% of the decrease across FAS1-4. At M619, RSA decreased from 0.399 in the excised domain to 0.039 in the complete chain. The independently determined crystal structure of isolated FAS1-4 (2VXP), shown in Fig 2a, gave values of 0.239 for the segment and 0.368 for M619. With the UniProt domain boundaries, FAS1-4 lost 10.0% and 9.3% of its isolated accessibility in chains A and B, respectively, compared with 13.6–17.7% for the other three FAS1 domains.

**Fig 2.**
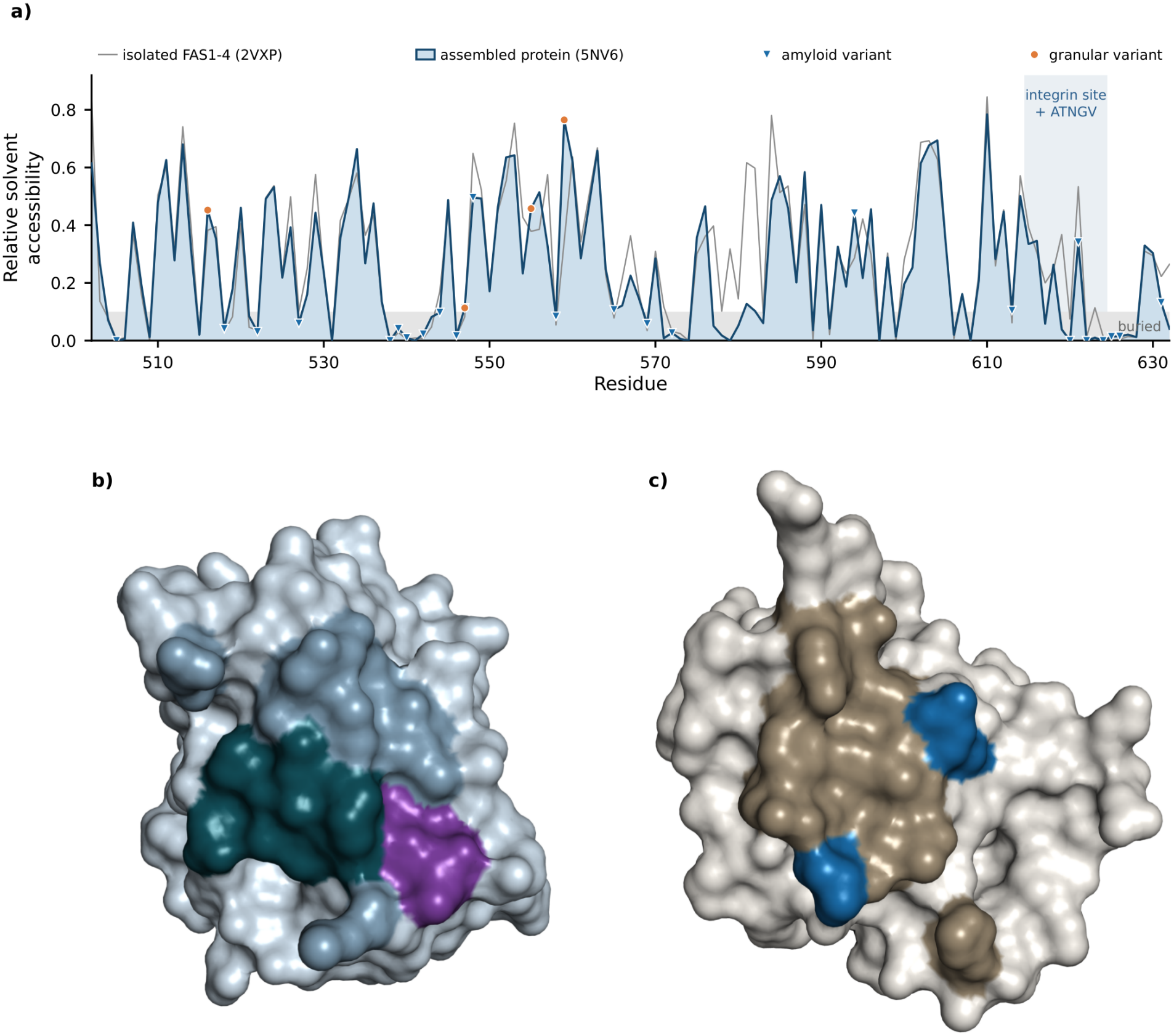
FAS1-3 partially shields the EPDIM–ATNGV segment of FAS1-4. (a) Relative solvent accessibility (RSA) of residues 502–632 in isolated FAS1-4 (PDB 2VXP, grey line) and in full-length TGFBIp (PDB 5NV6, chain A, dark blue). The horizontal grey band marks RSA < 0.10, and the vertical light-blue band marks residues 615–624. Blue triangles and orange circles indicate variants associated with amyloid and granular deposits, respectively, plotted at the RSA of the wild-type residue in 5NV6. (b, c) Open-book views of the interface in chain A of 5NV6. (b) On FAS1-4, teal marks EPDIM (615–619), purple marks ATNGV (620–624), and blue-grey marks footprint residues outside these motifs. (c) On FAS1-3, tan marks the reciprocal footprint and blue marks the dystrophy-associated sites R496 and P501. The footprint comprises residues whose RSA decreases by more than 0.05 when the partner domain is included.

To estimate the contribution of Arg464, we omitted its side-chain atoms beyond Cβ while keeping all other coordinates fixed. For the ATNGV window, this restored 20.6 of the 46.2 Å² buried by FAS1-3 across residues 620–624 in chain A (44.6%) and 25.2 of 50.6 Å² in chain B (49.9%). Ala620 and Thr621 accounted for most of the restored area. Across the longer segment 615–624, the corresponding fractions were 13.7% and 15.9% (Supplementary Table S9).

### Backbone amide shifts differ between tandem and isolated FAS1-4

Kang et al. [21] reported that the backbone amide chemical-shift perturbation (CSP) profile of FAS1-4 in the FAS1-3/FAS1-4 tandem was consistent with the crystallographic interface. In our reanalysis of 112 matched residues, median CSPs before centring were 0.398 and 0.099 ppm for contact and noncontact residues, respectively, with Biological Magnetic Resonance Data Bank (BMRB) entry 18466 as the isolated-domain reference, and 0.402 and 0.093 ppm with BMRB 11311. The CSPs at A620–G623 exceeded the respective thresholds with both references before and after centring, whereas V624 remained below all four thresholds (Supplementary Figures S3 and S4 and Supplementary Table S7). In each of these comparisons, the four largest CSPs occurred at L578, V579, G581 and T621 (S1 Data).

The largest absolute ¹⁵N shift difference within ATNGV (+3.80 and +3.83 ppm relative to BMRB 18466 and 11311, respectively) occurred at T621, whose amide nitrogen shares a peptide unit with the A620 carbonyl contacted by Arg464. At the flanking positions, proximity and CSPs did not correspond as closely. M619 lay within 5 Å of Arg464 in 5NV6 chain A but exceeded the threshold in only one of the four comparisons. V625 lay outside 5 Å and exceeded the threshold in two (Supplementary Figure S4 and Supplementary Table S10).

Solvent accessibility in the complete chain reflects both burial within the folded domain and additional shielding by neighbouring domains. Six of the eight substitutions in the FAS1-4 ATNGV window met the inclusion criteria for the deposit-class analysis below. Omitting FAS1-3 from the calculation changed the accessibility of the substituted position for five of those six variants. We therefore asked whether the association between burial and deposit class across TGFBIp depended on the additional shielding provided by neighbouring domains.

### Solvent accessibility at substituted positions is associated with deposit class

Of the 56 curated variants, five had conflicting phenotype assignments and two had only reports of mixed phenotypes. For four others (E131D, H403Q, M502V and G623R), the phenotype labels in Table 1 of the catalogue [4] fell outside both groups. The substituted residue in R666S was unresolved in chain A of 5NV6. The primary analysis therefore included 44 variants. In the intact chain, RSA at the wild-type residue was below 0.10 for 25 of 34 variants associated with amyloid deposits and 1 of 10 associated with granular deposits. The conditional odds ratio was 23.0, with an exact 95% confidence interval of 2.6–1138 (Fisher’s exact test, *p* = 5.3 × 10⁻⁴). Median RSA was 0.041 for variants associated with amyloid deposits and 0.442 for those associated with granular deposits (*U* = 35.5, *p* = 1.7 × 10⁻⁴, Fig 3a).

**Fig 3.**
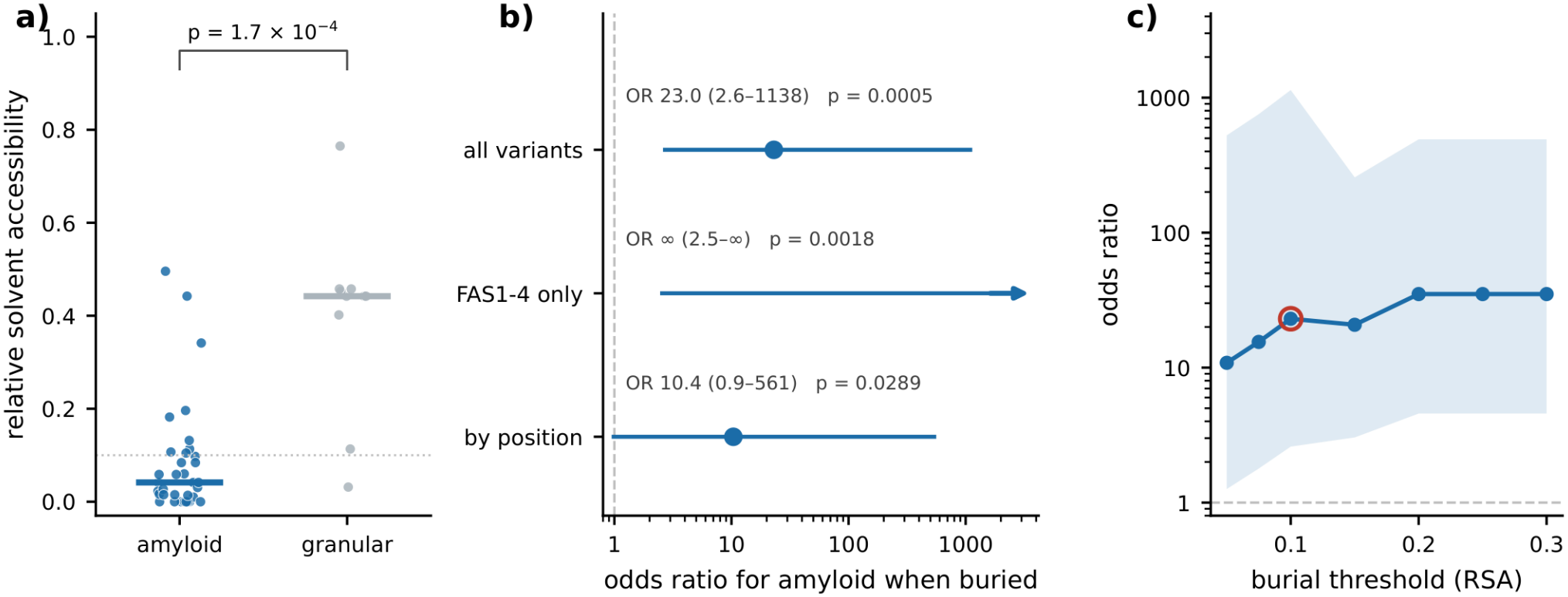
Solvent accessibility at TGFBIp substitution sites is associated with deposit class. (a) Relative solvent accessibility (RSA) of wild-type residues at substitution sites in 5NV6 chain A. Each point represents one variant (34 amyloid-associated and 10 granular-associated). Horizontal bars mark medians, and the dotted line marks RSA = 0.10. The displayed *p* value is from a two-sided Mann–Whitney U test. (b) Odds ratios for amyloid versus granular deposits at buried (RSA < 0.10) versus exposed sites, shown for all 44 variants, the 37 FAS1-4 variants and 32 positions with concordant deposit classes. The arrow starts at the lower confidence limit for the infinite FAS1-4 estimate. Displayed *p* values are from two-sided Fisher’s exact tests. (c) Odds ratios for all 44 variants across RSA thresholds from 0.05 to 0.30. The red ring marks the 0.10 threshold. In (b) and (c), points show conditional maximum-likelihood estimates, horizontal intervals and the shaded band show pointwise exact 95% confidence intervals, and dashed lines mark an odds ratio of 1.

Recalculating RSA for domains excised from the same 5NV6 coordinates gave 23 of 34 amyloid-associated variants and 1 of 10 granular-associated variants below 0.10 (conditional odds ratio = 17.6, exact 95% confidence interval of 2.0–860, Fisher’s exact test, *p* = 0.0025). Accessibility was unchanged between the excised-domain and full-chain calculations for 37 of the 44 variants. The only threshold crossing occurred at Ala620, the site of both A620P and A620D. Its RSA was 0.135 in excised FAS1-4 and zero in the complete chain.

The 44 variants mapped to 33 positions. For the position-level analysis, we retained positions whose variants agreed on deposit class, excluding Phe547 because F547C and F547S were associated with different classes. Across the remaining 32 positions, the conditional odds ratio was 10.4 (Fisher’s exact test, *p* = 0.029), with a wide exact 95% confidence interval that included 1 (0.9–560.7, Fig 3b). In a sensitivity analysis without an RSA cutoff, median RSA was 0.042 at the 26 amyloid-associated positions and 0.447 at the six granular-associated positions (*U* = 20, exact permutation *p* = 0.0033).

Five alternative rules for handling conflicting phenotype reports and variants associated with mixed deposits in granular corneal dystrophy type 2 (GCD2) yielded conditional odds ratios ranging from 6.9 to 26.6 (two-sided Fisher’s exact *p* values from 1.9 × 10⁻⁴ to 0.0078). The estimated odds ratio remained above 1 at every RSA threshold tested between 0.05 and 0.30 (Fig 3c). The association had the same direction when RSA was calculated from the R555W and R124H crystal structures (7ASG and 7AS7, respectively).

### The association persists within FAS1-4 and after excluding variants in residues 611–633

Eleven of the 44 variants mapped to the amyloidogenic peptide spanning residues 611–633, and all 11 were associated with amyloid deposits. After we excluded these 11 variants, the conditional odds ratio for the remaining 33 was 22.7 (Fisher’s exact test, *p* = 0.0015).

Within FAS1-4, RSA at the substituted position was below 0.10 for 25 of 32 variants associated with amyloid deposits and zero of five associated with granular deposits. Median accessibility was 0.036 and 0.458, respectively. The conditional odds ratio estimate was infinite, with an exact 95% confidence interval of 2.5 to infinity (Fisher’s exact test, *p* = 0.0018, Fig 3b). Outside FAS1-4, the comparison included two amyloid-associated and five granular-associated variants.

### Accessibility gives the best fit among single-predictor models

RSA gave the highest McFadden’s pseudo-R² among the single-predictor models (0.432, Table 1). Adding RSA to models containing conservation, CamSol solubility, mCSM-predicted stability change or AlphaMissense improved fit in all four cases (likelihood-ratio tests, all *p* < 0.004). In the reverse comparisons, all four *p* values exceeded 0.10. For AlphaMissense, the *p* values were 0.0033 for adding RSA and 0.107 for adding AlphaMissense to RSA. Adding the FAS1-4 indicator to the RSA-only model gave a likelihood-ratio statistic of 4.36 (nominal *p* = 0.037).

**Table 1.** Nested logistic regression models of amyloid versus granular deposit class in 44 *TGFBI* variants. RSA denotes relative solvent accessibility at the substituted position. The RSA-only model had a McFadden’s pseudo-*R*² of 0.432. LR denotes the likelihood-ratio statistic (1 d.f. for each comparison). The *p* values are nominal. S2 Data gives the model coefficients and 95% confidence intervals.

| **Predictor** | **Single-predictor McFadden’s pseudo-*R*<sup>2</sup>** | **Add RSA to predictor-only model (LR, *p*)** | **Add predictor to RSA-only model (LR, *p*)** |
|---|---|---|---|
| Per-site conservation across 126 orthologues | 0.078 | 16.81, 4.1 × 10<sup>−5</sup> | 0.09, 0.77 |
| Change in CamSol intrinsic solubility (seven-residue window) | 0.243 | 9.30, 0.0023 | 0.38, 0.54 |
| mCSM-predicted ΔΔG | 0.133 | 14.24, 1.6 × 10<sup>−4</sup> | 0.09, 0.76 |
| AlphaMissense score | 0.304 | 8.65, 0.0033 | 2.60, 0.11 |
| FAS1-4 membership (yes/no) | 0.201 | 15.27, 9.3 × 10<sup>−5</sup> | 4.36, 0.037 |

The median change in the CamSol intrinsic solubility score at the substituted position was +0.58 for amyloid-associated variants and −0.36 for granular-associated variants. Stenvang et al. [15] previously reported reduced solubility for variants associated with granular corneal dystrophy types 1 and 3. RSA values from mCSM correlated closely with those from our analysis (Spearman’s *ρ* = 0.956) and yielded a conditional odds ratio of 20.1 at the same threshold of 0.10 (Fisher’s exact test, *p* = 9.7 × 10⁻⁴).

### AlphaMissense classifies nine dystrophy-associated variants as likely benign

Using the published thresholds [22], AlphaMissense classified 9 of the 44 dystrophy-associated variants as likely benign. These included 6 of the 10 variants assigned to the granular group and 3 of the 34 assigned to the amyloid group. Among them were R124H (score 0.166) and R555W (score 0.131), two of the five variants that together accounted for 75% of the cases compiled in a worldwide literature survey [23]. Across 595 structurally resolved positions, the mean AlphaMissense score for the 19 possible substitutions at each position correlated inversely with RSA (Spearman’s *ρ* = −0.536, *p* = 1.7 × 10⁻⁴⁵).

### Periostin shares the FAS1-4 contact geometry

Periostin is expressed in the human corneal epithelium [24]. It was detected by liquid chromatography–tandem mass spectrometry in one corneal amyloid deposit sample from a patient with the *TGFBI* H626R variant, at an estimated relative abundance of 1.06 mol% [25]. The 2022 International Society of Amyloidosis nomenclature did not list periostin among human amyloid fibril proteins [26].

In the two periostin structures (5YJG and 5YJH [27]), Arg458 lay within 5 Å of T616–G619 and farther than 5 Å from V620, reproducing the contact pattern across the five aligned positions in TGFBIp (Supplementary Figure S4a). Asn220, Asn355 and Asn618 met the intradomain contact criteria in 5YJG. In 5YJH, Asn355 and Asn618 met the criteria, whereas the Asn220 side-chain oxygen lay 4.64 Å from the backbone nitrogen of Val101 (Supplementary Table S8).

In gnomAD v4, the observed-to-expected ratios for missense variation were 0.957 for *TGFBI* and 0.943 for *POSTN*. Of the distinct amino acid substitutions reachable by a single-nucleotide change, 9 of 30 had a positive allele count in the periostin TTNGV window (residues 616–620), compared with 6 of 30 in the TGFBIp ATNGV window (residues 620–624). The highest proportion among the windows examined was in TGFBIp FAS1-3 (10 of 27). In both proteins, the FAS1-4 motif region had lower solvent accessibility in the parent chain than in the excised domain (Table 2).

**Table 2.** FAS1 domain packing and motif-window accessibility in TGFBIp and periostin. Values are means for chains A and B of 5NV6 for TGFBIp and for chain A of 5YJG and of 5YJH for periostin. Individual chain values are given in parentheses in the order listed. Domain burial was calculated as the fraction of the solvent-accessible surface area (SASA) of the excised domain lost in the parent chain, using the contiguous domain boundaries defined in Methods. The interface area is the total SASA lost across both domains when calculated as a pair. For the aligned motif-containing segments (TGFBIp residues 615–624 and periostin residues 611–620), window RSA is the summed SASA divided by the sum of the residue-specific theoretical maxima. The decrease is the window RSA in excised FAS1-4 minus that in the parent chain, averaged over the two chains or structures.

| **Quantity** | **TGFBIp** | **Periostin** |
|---|---|---|
| Fraction of FAS1-1 surface buried in the parent chain | 0.134 (0.129, 0.138) | 0.122 (0.117, 0.126) |
| Fraction of FAS1-2 surface buried in the parent chain | 0.181 (0.178, 0.183) | 0.174 (0.173, 0.176) |
| Fraction of FAS1-3 surface buried in the parent chain | 0.135 (0.132, 0.138) | 0.133 (0.131, 0.135) |
| Fraction of FAS1-4 surface buried in the parent chain | 0.075 (0.083, 0.067) | 0.066 (0.066, 0.067) |
| Total buried surface area at the FAS1-3/FAS1-4 interface (Å<sup>2</sup>) | 1008 (1000, 1017) | 1074 (1068, 1081) |
| Decrease in area-weighted RSA across the ten-residue window | 0.092 (0.090, 0.094) | 0.067 (0.068, 0.067) |

Among the 62 species represented for both genes, FAS1-4 contained at least one cysteine in three TGFBIp sequences and in none of the periostin sequences. In the larger *TGFBI* alignment, 9 of 126 sequences contained a cysteine in FAS1-4. The corresponding counts were 126, 126 and 125 for FAS1-1, FAS1-2 and FAS1-3.

In the matched comparison, partition-level estimates of the ratio of nonsynonymous to synonymous substitution rates (*ω* = dN/dS) were below 1 in both paralogues and peaked at FAS1-3 (Supplementary Table S2). A weighted test on log *ω* rejected a constant ratio of *ω* between the paralogues across the four FAS1 domains (*Q* = 41.26, 3 d.f., *p* = 5.8 × 10⁻⁹, S3 Data). The branch-site unrestricted statistical test for episodic diversification (BUSTED) detected evidence of episodic diversifying selection only in the CROPT partition of *POSTN*, outside the FAS1 tandem (LR = 23.79, nominal *p* = 3.4 × 10⁻⁶). Profiles for the two *Drosophila* tandem proteins are shown in Supplementary Figure S1.

### Backbone geometry and local frustration across the FAS1 family

For the 129 of 194 FAS1 domains with available AlphaFold models, we measured backbone *φ* and calculated single-residue frustration indices using FrustraEvo [28] at the alignment position corresponding to G623 in human TGFBIp. Both calculations used the coordinates of the domains excised *in silico*. At this position, *φ* was positive in 81 of 91 glycines and in 1 of 38 non-glycine residues (sample odds ratio = 299.7, Fisher’s exact *p* = 6.1 × 10⁻²²). All 81 glycines with positive *φ* had angles above +90°. The sole non-glycine with positive *φ* was a phenylalanine at +24.2°. Alanine and serine were the most frequent non-glycine residues (14 and 8, respectively). In all 10 Viridiplantae domains, the position was occupied by isoleucine, leucine or valine, each at negative *φ* (Supplementary Table S5).

At the position corresponding to G623, FrustraEvo classified all 91 glycines as neutral, including the 10 with non-positive *φ*. Of the 38 non-glycine residues, 22 were minimally frustrated and 16 were neutral (Fisher’s exact test, *p* = 6.2 × 10⁻¹⁵). The phenylalanine with positive *φ* was among the minimally frustrated residues. The median single-residue frustration index was −0.418 for glycine and 0.709 for other residues (two-sided Mann–Whitney *U* = 773, *p* = 7.9 × 10⁻⁷). The nominal *p* values for the backbone and frustration analyses are descriptive because the tests did not account for shared ancestry among the domains. None of the 129 modelled domains was classified as highly frustrated at this position (Supplementary Table S5). FrustraEvo information content for the distribution of frustration states was 0.691 at this column, compared with a median of 0.181 across the 134 reference-aligned columns.

### Evolutionary history of the FAS1 tandem

In the maximum-likelihood tree of 194 FAS1 domains from nine taxonomic groups, the four domains from human and mouse TGFBIp and periostin formed a separate four-tip clade at each of positions 1–3 (Supplementary Figure S2). Support values from the Shimodaira–Hasegawa-like approximate likelihood-ratio test (SH-aLRT) and ultrafast bootstrap (UFBoot) were 99.7/100, 99.1/100 and 97.9/100 for positions 1, 2 and 3, respectively. With the tree rooted for display, the smallest clade containing the four FAS1-4 domains comprised 167 of the 194 tips (SH-aLRT/UFBoot, 88.8/58). Domain numbers denote the order of the domains along the polypeptide chain.

Among 147 protein sequences retrieved from 12 non-vertebrate deuterostome species, we detected four FAS1 domains in 14 sequences. We aligned each of the 56 detected domains to human TGFBIp FAS1-4 and examined the window corresponding to residues 620–624. At the aligned positions, 12 windows contained ATNGV, 51 contained the NGV core and 53 contained glycine at the position corresponding to G623. Windows containing NGV with different flanking residues occurred in *Branchiostoma floridae, B. belcheri* and *Ciona intestinalis*. Exact ATNGV was also detected in three *B. lanceolatum* sequence records.

The annotation-based survey retrieved 46 protein sequences from five echinoderm species. Of the 39 sequences that met the length criterion of 300–1,400 residues, 37 had two detected FAS1 domains and none had four. The presence of four-domain FAS1 proteins with an aligned NGV core in non-vertebrate chordates and hemichordates is consistent with both features predating the duplication that gave rise to *TGFBI* and *POSTN*. Given the limits of sequence retrieval and domain detection, the state in the deuterostome ancestor remains unresolved.

## Discussion

The three ATNGV copies in TGFBIp allow us to compare the same sequence at equivalent positions in a single protein. All three share a pattern of contacts within the folded domain. Two copies contact a neighbouring domain, yet all eight curated substitutions within the three copies occur in FAS1-4. In periostin, Arg458, the counterpart of TGFBIp Arg464, contacts the first four residues of TTNGV.

### What the three ATNGV copies have in common

In both chains of 5NV6, the invariant glycine in each ATNGV copy adopts a positive-*φ* conformation in a region of the Ramachandran plot occupied only by glycine in this structure. The preceding asparagine connects this segment to three backbone groups distant in sequence. The FAS1-1 ATNGV window was also highly conserved, and its calculated solvent accessibility was unchanged after computational excision of the domain. These recurring features of the fold may help explain why the Asn–Gly pair is conserved even in the absence of an interdomain contact. The amyloid propensity of the motif-bearing FAS1-4 segment may be an incidental consequence of constraints on the native fold.

### Interdomain contacts and burial at disease-associated positions

Dystrophy-associated variants cluster in FAS1-4, and previous studies linked deposit class to the stability of that domain [10,16]. Stenvang et al. [15] found that lattice-associated substitutions at buried FAS1-4 positions reduced stability. Molecular dynamics studies of isolated FAS1-4 compared wild type with the fibril-forming A546T variant and the nonfibrillating R555W and R555Q variants [29,30]. In our analysis, solvent accessibility at substituted positions was associated with deposit class in the full-length structure and after computational excision of the individual domains. Kim et al. [30] reported less favourable solvation for R555W and R555Q and found that Trp555 packed against hydrophobic residues in the R555W simulations. Our RSA value at position 555 (0.458) was calculated for wild-type Arg555 in full-length TGFBIp. Accessibility gave the best single-predictor fit and improved models based on conservation, predicted solubility, predicted stability or AlphaMissense (Table 1). AlphaMissense was developed to predict pathogenicity [22]. Our analysis assessed its additional information about deposit class among dystrophy-associated variants.

Contact with FAS1-3 reduces solvent accessibility across residues 615–624, which include the integrin-binding motif EPDIM and the ATNGV sequence. Burial of aggregation-prone segments is common in native globular proteins [31,32]. Three of the 37 FAS1-4 variants mapped to two positions within the 12-residue footprint of FAS1-3 (Fig 2b). Under a uniform distribution across the 131 FAS1-4 residues, 3.4 variants would be expected in this footprint. The Gln201–Ala359 contact in FAS1-2 and the corresponding Arg458 contact in periostin show that an interdomain contact at this position is insufficient to explain the distribution of the curated variants.

Sørensen et al. [33] showed that the Y571–R588 peptide seeded fibrillation of isolated A546T FAS1-4 in vitro. Three of the four residues with the largest CSPs lie within the part of this segment that contacts FAS1-3 in 5NV6 (S1 Text). At the remaining site, T621, the amide ¹⁵N shift difference could reflect a change in local backbone conformation, a change in hydrogen bonding to the A620 carbonyl, or both [34,35]. The available assignments cannot distinguish these contributions or establish whether the contact with Arg464 caused the shift.

Both paralogues have four FAS1 domains and occur in the cornea. Missense substitutions were observed in both FAS1-4 motif windows in gnomAD. Periostin buries slightly more surface area at the FAS1-3/FAS1-4 interface than TGFBIp does (1074 Å² compared with 1008 Å², Table 2). Interdomain packing reduces solvent accessibility in the motif region of both proteins (see S1 Text for the C-terminal regions).

Whether differences in evolutionary constraint between the paralogues contribute to their different disease associations remains open. In one H626R corneal amyloid deposit sample, the estimated relative abundances of periostin and TGFBIp were 1.06 and 11.08 mol%, respectively [25].

### Interdomain shielding in the folded precursor and HtrA1-mediated processing

Low et al. [18] characterised fibrils formed by the 23-residue G623R peptide (residues 611–633), with the altered ATNRV motif in the fibril, and showed that lipocalin-type prostaglandin D synthase inhibited fibril formation and promoted disaggregation. Jiang et al. [19] resolved the ordered core (residues 569–609) of fibrils formed by the recombinant V624M construct (residues 503–657) and used the structure to design peptides that reduced aggregation *in vitro*, an application highlighted by Enghild [36]. They also proposed that destabilisation of the native FAS1-4 fold could promote aggregation. The FAS1-3/FAS1-4 contact offers a way to examine an earlier step in the folded precursor, before release of an amyloidogenic fragment.

Poulsen et al. found that HtrA1 cleaved isolated wild-type FAS1-4 inefficiently *in vitro*, and that the four lattice-associated variants tested were more susceptible to cleavage [13]. In healthy corneas, N-terminal processing of TGFBIp yields fragments that retain FAS1-4 [13]. HtrA1 cleavage of the variant domains generated peptides that formed amyloid fibrils *in vitro*. One cluster of cleavage sites lay within residues 615–635 [13]. This cluster overlaps the segment shielded by FAS1-3 in the crystal structure. HtrA1 has also been detected in corneal amyloid deposits [25,37]. In calcium-activated gelsolin, domain G3 covers the furin cleavage site in G2, and substitutions engineered at the G2–G3 interface increase susceptibility to cleavage [38].

Venkatraman et al. [39] identified compounds that delayed or prevented the appearance of some amyloidogenic peptides during limited trypsin digestion of isolated FAS1-4 variants. Whether FAS1-3 limits HtrA1 cleavage near the ATNGV motif in folded TGFBIp remains unknown.

## Limitations

The primary comparison included 44 dystrophy-associated variants at 33 positions. Substitutions at the same position shared the same reference-structure accessibility value. When the analysis was repeated using one entry per position, the odds ratio remained above 1, but its exact 95% confidence interval was wide and included 1 (0.9–560.7). Deposit assignments relied on published clinical reports and may be affected by differences in ascertainment and phenotyping. The analysis therefore addresses deposit class within a curated set of dystrophy-associated variants. The performance of the accessibility threshold and the regression models in an independent set remains unknown.

The primary accessibility calculations used wild-type coordinates from chain A of 5NV6. Computational domain excision and side-chain atom omission kept the retained coordinates fixed. The recovered surface area measures geometric occlusion in those coordinates and does not predict the effects of an Arg464 substitution, structural relaxation or changes in interaction energy. When the two 5NV6 chains were superposed on FAS1-4, the root-mean-square deviation (RMSD) was 0.34 Å over 131 Cα atoms, and the corresponding FAS1-3 Cα positions differed by a median of 3.0 Å (maximum 7.6 Å). Direct superposition of FAS1-3 gave an RMSD of 0.66 Å, consistent with a difference in relative domain orientation between the two crystal chains. The deposit-class association had the same direction in the two additional crystal structures, with smaller odds ratios. The extent of interdomain motion in solution and the effects of individual substitutions on shielding, proteolysis and aggregation remain to be tested. The tandem and isolated-domain NMR assignments were obtained under different solution conditions, and both comparisons used the same tandem assignments. The residue-level comparison with Arg464 was exploratory.

The matched paralogue comparison used unmasked codon alignments for both *TGFBI* and *POSTN*. A sliding-window screen with the same identity and mismatch thresholds for both genes flagged 16 of 62 *TGFBI* and 11 of 62 *POSTN* sequences. In a separate 76-species *TGFBI* analysis, masking changed per-domain *ω* estimates by at most 3.7%. The sensitivity of the matched comparison to masking both alignments remains untested. The family-level backbone and frustration analyses used the 129 of 194 FAS1 domains with AlphaFold models, with uneven coverage across taxonomic groups.

## Conclusions

All three ATNGV copies share a local arrangement of asparagine and glycine, yet all eight curated substitutions within these windows map to FAS1-4. In both chains of 5NV6, the FAS1-4 motif window is the least accessible of the three. The distal side-chain atoms of Arg464 account for nearly half of the surface area shielded by FAS1-3 across this five-residue window at fixed coordinates. The association between burial and amyloid deposits persisted both when we excluded all 11 variants in residues 611–633 and, in a separate analysis, when we recalculated accessibility for excised domains. Whether interdomain shielding affects proteolysis or aggregation remains to be tested.

## Materials and Methods

### Domain boundaries

Supplementary Table S6 compares three sets of boundaries for the FAS1 domains of TGFBIp. These are the UniProt annotations, the boundaries reported in the full-length structure study [17], and the contiguous ranges used in this study. We used the UniProt boundaries to compare surface burial across the four FAS1 domains. We therefore defined FAS1-4 as residues 502–632 in both chains of 5NV6, which were modelled to residue 637 in chain A and 635 in chain B. The residue-level analysis in chain A compared excised FAS1-4 (502–632) with the FAS1-3/FAS1-4 pair (375–632). We used the contiguous ranges in Supplementary Table S6 for Table 2, Supplementary Tables S1 and S3, and the sensitivity analysis in which we recalculated RSA for all 44 variants using excised domains. The Arg464 analysis used the same contiguous spans for excised FAS1-4 (502–635) and the pair (375–635). The periostin ranges in Table 2 were 97–233, 234–368, 369–495 and 496–631 for FAS1-1 through FAS1-4, respectively.

### Structures and solvent accessibility

We computed solvent-accessible surface areas using the Shrake–Rupley algorithm as implemented in Biopython [40,41] with a probe radius of 1.4 Å and 100 surface points per atom. We analysed each chain separately after removing waters, ions and ligands. We calculated relative solvent accessibility (RSA) by dividing each residue’s surface area by the theoretical maximum for its residue type reported by Tien et al. [42]. We used chain A of the wild-type TGFBIp crystal structure (5NV6 [17]) for the primary variant-level analysis and compared domain burial and ATNGV window accessibility in both chains A and B. For comparison with isolated FAS1-4, we used the crystal structure 2VXP [43] and the first model of the NMR structure 2LTB [12]. We used 7ASG, 7AS7 and 7ASC [14] for additional domain-level burial calculations. The variant-level sensitivity analysis used chain A of 7ASG (R555W) and 7AS7 (R124H). We restricted the use of 7ASC (4.80 Å resolution) to domain-level calculations.

We calculated burial on assembly as the RSA of each residue in its computationally excised domain minus its RSA in the complete chain. To quantify the effect of FAS1-3 on FAS1-4 in chain A, we calculated RSA for FAS1-4 alone and for the FAS1-3/FAS1-4 pair, keeping the 5NV6 coordinates fixed. For all five- and ten-residue windows, we divided the summed solvent-accessible surface area (SASA) by the sum of the residue-specific theoretical maxima. For the comparison in Table 2, the ten-residue windows were 615–624 in TGFBIp and 611–620 in periostin. We calculated the total buried interface area as the sum of the SASAs of the two domains calculated separately minus the SASA of the domain pair. For periostin (UniProt Q15063), we averaged predicted local distance difference test scores from the AlphaFold model [44] separately for each annotated domain and for the C-terminal region (residues 629–836). We obtained alternative-sequence annotations from the same UniProt entry.

### Contacts within and between FAS1 domains

We screened the deposited asparagine side-chain orientations in both 5NV6 chains and chain A of 5YJG and 5YJH [27]. We required an OD1 contact with at least one non-proline backbone N and ND2 contacts with at least two backbone carbonyl O atoms. Each contact required a sequence separation of at least three residues, a heavy-atom distance ≤3.5 Å and an angle ≥90° at the acceptor oxygen (CG–OD1–N or C–O–ND2). These geometric criteria do not determine hydrogen positions.

For the interdomain comparison, we measured the minimum heavy-atom distance from Gln201 or Arg464 to each residue of the corresponding ATNGV copy in 5NV6, 7ASG and 7AS7. We used the same procedure for Arg458 and TTNGV in periostin. We defined proximity as a distance <5 Å and measured side-chain nitrogen to carbonyl oxygen distances separately. The paired comparison of AlphaFold models [44,45] is described in S1 Text (Supplementary Figure S5).

We repeated the SASA calculation for the FAS1-3/FAS1-4 pair after removing CG, CD, NE, CZ, NH1 and NH2 of Arg464 from each 5NV6 chain separately. We retained Cβ and fixed all remaining coordinates. For each window, we divided the increase in its SASA after atom omission by the decrease in its SASA upon inclusion of FAS1-3. We repeated the calculation at 960 surface points per atom.

### Backbone amide chemical-shift analysis

We compared the published backbone amide assignments for the FAS1-3/FAS1-4 tandem (Table 1 of Kang et al. [21]) with two independent assignments for isolated wild-type FAS1-4 (BMRB 18466 [46] and BMRB 11311 [47]). All comparisons used the same 112 positions within residues 515–633, with both amide shifts assigned in all four datasets. We calculated CSP as √[(ΔδH)² + (ΔδN/5)²], where ΔδH and ΔδN are the signed proton and nitrogen chemical-shift differences in ppm (tandem minus isolated for the tandem comparisons). We calculated the percentage contribution of ¹⁵N to squared CSP as 100 × (ΔδN/5)²/CSP². The threshold was the median CSP plus 3 × 1.4826 × the median absolute deviation, calculated separately for each comparison. We classified a residue as a contact if any of its heavy atoms lay <5 Å from a heavy atom of FAS1-3 (residues 375–498) in chain A of 5NV6. In a sensitivity analysis of the two tandem comparisons, we subtracted the median signed difference for each nucleus before recalculating CSPs and thresholds. We repeated both analyses with multipliers of 2.5 and 3.5 in place of 3. The 12 settings shared the same tandem assignments. We compared the two isolated wild-type datasets and isolated R555W (BMRB 18467 [48]) with its wild-type reference (BMRB 18466 [46]). Supplementary Table S11 lists the measurement conditions.

### Deposited fibril structures and their constructs

We analysed the deposited mmCIF files for the G623R peptide fibrils (8HGA and 8HIA [18]) and the V624M fibril (9OEK [19]). We determined the span of the ordered core from the residues with atomic coordinates in the first model of each entry. We obtained the construct boundaries separately from the deposited sequence alignments and expressed all residue ranges in human TGFBIp numbering (UniProt Q15582).

### Interface footprints and the circular-shift null

Using chain A of 5NV6, we defined the footprint of each domain as the residues whose RSA decreased by more than 0.05 when the partner domain was included. We applied this cutoff to RSA differences rounded to three decimal places. On FAS1-4, we tested overlap with residues 569–609 and 571–588 separately. On FAS1-3, we tested overlap with variant positions over residues 375–501 and repeated the test over the UniProt span (375–498). For each test, we held the comparison sites fixed and counted their overlap with the footprint at every circular shift across the modelled residues in sequence order. The one-sided *p* value was the fraction of shifts, including the unshifted arrangement, with at least as much overlap as observed. The results are reported in the supplementary material.

### Variants and deposit phenotypes

We extracted one record per entry in Table 1 of the curated mutation update [4] and excluded entries involving compound heterozygotes or non-missense variants. We based assignments solely on the phenotype labels in Table 1. We grouped lattice corneal dystrophies and polymorphic corneal amyloidosis as amyloid, and granular, Reis–Bücklers, Thiel–Behnke and epithelial basement membrane dystrophies as granular. We treated entries explicitly labelled GCD2 and those describing lattice-like lines as mixed. For the primary analysis, we set aside mixed entries and those with labels outside both groups, including “Schnyder-like”, which occurred only for E131D. We left G623R unassigned because Table 1 lists its phenotype as “CD map-like”, although the authors discuss G623R under atypical lattice corneal dystrophy in section 2.2.9 [4]. We included a variant if its substituted position was resolved in chain A of 5NV6 and at least one eligible entry remained, with all eligible entries agreeing on the deposit class. In separate sensitivity analyses, we assigned variants with conflicting entries to the class of the first eligible entry for that variant in Table 1 of the catalogue [4], the opposite class or the majority class, leaving ties unassigned under the majority rule. In two further analyses, we assigned variants with only mixed entries to the amyloid or granular class, respectively. The supplementary material describes the assignments for L559V, G623D [49,50] and R124H.

We used UniProt FAS1 boundaries (Supplementary Table S6) for the domain tallies and assigned residues 43–102 to CROPT. We counted all 56 curated variants when comparing FAS1-4 with the rest of the protein. For the LOVD comparison, we counted each distinct amino acid substitution absent from the curated catalogue once. In the position-level analysis, we counted each position once if all variants included in the primary analysis at that position shared a deposit class and excluded discordant positions.

### Sequences and species sets

The human reference protein sequences were UniProt Q15582 for TGFBIp (683 residues) and Q15063 for periostin (836 residues) [51]. The corresponding Ensembl reference transcripts were ENST00000442011 and ENST00000379747, respectively [52]. For conservation and motif analyses, we used TGFBIp sequences from 126 species, including the human reference, with orthologues obtained from Ensembl Compara [52]. Codon-based selection analyses of *TGFBI* used the 76-species subset, and the matched comparison with *POSTN* used the 62 species represented in both codon alignments. The reproduction package lists species membership. The comparison of four-domain tandems (Supplementary Figure S1) used the same 62 vertebrate species for *TGFBI* and *POSTN*, and 41 and 42 *Drosophila* species for fasciclin-1 and for midline fasciclin, respectively.

### Alignments and the gene-model quality screen

We aligned protein sequences with MAFFT L-INS-i [53] and used FAMSA [54] to assess the sensitivity of per-site conservation estimates to aligner choice. We aligned coding sequences to the protein alignment while preserving codon boundaries.

In the translated 76-species *TGFBI* alignment, we identified each sequence’s closest match by amino acid identity across comparable positions. We flagged sequences if identity exceeded 80% and the mismatch rate exceeded 40% in any non-overlapping block of 25 comparable amino acid positions. For flagged sequences, we masked non-overlapping blocks of 25 codons that contained at least 10 comparable positions and exceeded 40% mismatch. We repeated the selection analyses after masking 30 blocks across 14 species. The matched *TGFBI*–*POSTN* comparison used unmasked alignments for both genes. We screened both matched alignments using the same identity and mismatch thresholds, with sliding windows of 25 comparable amino acid positions.

### Positional projection of the motif window

We mapped residues 620–624 of human TGFBIp FAS1-4 to five columns of the FAS1 domain sequence alignment and used the residues in those same columns to define the corresponding windows in FAS1-1, FAS1-2 and FAS1-3. We used the columns corresponding to N622 and G623 for the family-wide residue counts and the latter for backbone comparisons. We counted sequences with at least one cysteine per FAS1 domain in the 126-sequence alignment and in translated partitions of both genes for the 62 matched species.

### Conservation, solubility, stability and pathogenicity scores

We calculated conservation at each site as the fraction of non-gap sequences matching the human reference residue in the 126-sequence alignment. We calculated mutant-minus-wild-type differences in CamSol intrinsic solubility scores [55] at pH 7.0 for the substituted position, the mean across a centred seven-residue window and the whole protein. Table 1 reports the seven-residue measure, which gave the best single-predictor fit of the three. We used mCSM-predicted stability changes (ΔΔG) based on chain A of 5NV6 [56] and repeated the primary deposit-class comparison using the RSA values supplied by mCSM. We obtained AlphaMissense scores and classification labels for Q15582 from the published proteome-wide dataset [22]. For each comparator, including binary FAS1-4 membership (residues 502–632), we fitted logistic regression models of deposit class with RSA alone, the comparator alone and both terms. We summarised single-predictor fit with McFadden’s pseudo-*R*² and used likelihood-ratio tests to assess the addition of each term. We coded amyloid as 1 and granular as 0. S2 Data reports model-based standard errors, 95% Wald confidence intervals and two-sided Wald *p* values for individual coefficients.

### Population variation in gnomAD

We obtained gene-level observed-to-expected ratios for missense variation in *TGFBI* and *POSTN* from gnomAD v4 [57]. For each of the four five-codon windows in TGFBIp and the FAS1-4 window in periostin, we enumerated the amino acid substitutions reachable by a single nucleotide change in each reference codon. We excluded synonymous and stop-generating changes and counted each distinct amino acid substitution once per position. We counted a substitution as observed if at least one corresponding allele in gnomAD had a positive allele count. We compared the counts of observed and unobserved substitutions across the four TGFBIp windows using Pearson’s chi-square test.

### Backbone dihedral angles and glycine frequencies

We calculated backbone *φ* and *ψ* angles with Biopython for chains A and B of 5NV6 and pooled residues with both angles defined. We calculated the fraction of glycine among residues with *φ* > +140° and *ψ* < −120°. For each ATNGV glycine in chain A, we also calculated the glycine fraction around the observed point (*φ*, *ψ*) and the reflected point (−*φ*, −*ψ*), using a circular distance of less than 25° in each angle. We obtained the amino acid composition at the column corresponding to G623 from the alignment of 194 FAS1 domains [58].

### Phylogeny and selection analyses

We inferred separate maximum-likelihood trees for *TGFBI* and *POSTN* from their matched nucleotide alignments under GTR+F+G4 in IQ-TREE 3.1.4 [59]. Using the corresponding tree in HyPhy [60], we fitted a separate MG94×REV model with one *ω* across branches for each partition (CROPT and the four FAS1 domains) and obtained 95% profile-likelihood confidence intervals. We used BUSTED [61] to test for episodic diversifying selection in each partition of each gene. For BUSTED, HyPhy calculated *p* as half the upper-tail probability of a χ² distribution with two degrees of freedom. To test whether the ratio of *ω* between genes was constant across the four FAS1 domains, we fitted an additive model to log *ω* with gene and domain effects. We used inverse-variance weights estimated from the confidence intervals on the log scale and compared the weighted residual sum of squares, *Q*, with a χ² distribution with three degrees of freedom. For the coefficient estimates in S3 Data, we treated the estimated inverse variances as fixed and used the normal approximation for confidence intervals and two-sided Wald tests.

We used fixed effects likelihood (FEL) [62] to identify codons under purifying selection, defined by a nonsynonymous rate below the synonymous rate and nominal *p* < 0.05. Within each partition, we compared the fractions of these codons between genes using Fisher’s exact test. We repeated the comparison using the original FEL estimates at two minimum occupancy thresholds, 50% and 80%. We defined occupancy as the fraction of sequences with an unambiguous, gap-free codon at that position.

### Ancestral sequence reconstruction

We inferred a maximum-likelihood tree from the 126-sequence TGFBIp protein alignment (1,094 columns) in IQ-TREE 3.1.4 [59]. ModelFinder selected JTT+I+R4 using the Bayesian information criterion [63]. We assessed branch support with 1,000 ultrafast bootstrap replicates [64] and 1,000 SH-aLRT replicates. We reconstructed ancestral sequences on the inferred topology under the same model using marginal empirical Bayes. We rooted the tree on the elephant shark (*Callorhinchus milii*) and identified the most recent common ancestors of representative species for six clades (Euteleostomi, Tetrapoda, Amniota, Mammalia, Eutheria and Primates). For Fig 1c, we mapped reconstructed states to human TGFBIp residues 611–632 and extracted their marginal posterior probabilities from the archived IQ-TREE state file.

### The FAS1 family phylogeny and the outgroup survey

We aligned 194 individual FAS1 domain sequences from nine taxonomic groups [58] using MAFFT L-INS-i [53]. We inferred a maximum-likelihood tree from the 355-column alignment in IQ-TREE 3.1.4 [59] under *Q*.PFAM+R5, selected by ModelFinder [63]. We assessed branch support with 1,000 ultrafast bootstrap replicates [64] and 1,000 SH-aLRT replicates.

We retrieved 147 protein records from 12 non-vertebrate deuterostome species by searching NCBI Protein for “fasciclin”, “periostin”, “transforming growth factor-beta-induced” and “beta-ig-h3”. We screened the 100 sequences of 300–1,400 residues by local alignment against the eight FAS1 domains of human TGFBIp and periostin, using the BLASTP scoring scheme in Biopython [41]. At each iteration, we accepted the highest-scoring hit if its score was at least 45, masked the aligned span and repeated the search. For proteins with exactly four detected domains, we numbered the domains from the N-terminus and aligned each globally to human TGFBIp FAS1-4 to map the positions corresponding to residues 620–624.

### Local energetic frustration

We analysed single-residue frustration [65] using FrustraEvo [28], which computes frustration indices with frustratometeR [66]. We matched the ungapped domain sequences to AlphaFold models and submitted the excised coordinates and corresponding alignment rows for 129 of the 194 FAS1 domains. We used human TGFBIp FAS1-4 (UniProt Q15582) as the reference for residue numbering. We extracted the frustration states and per-column frustration information content from the FrustraEvo output. The server classified indices above 0.55 as minimally frustrated and indices below −1 as highly frustrated. At the alignment position corresponding to G623, we calculated backbone *φ* from the same domain coordinates using Biopython. The supplementary material describes model coverage and the 16-domain controls.

### Statistics

We tested the association between deposit class (amyloid or granular) and burial at the substituted position (RSA < 0.10) using a two-sided Fisher’s exact test. For the deposit-class contingency analyses, we estimated conditional maximum-likelihood odds ratios and calculated equal-tailed exact 95% confidence intervals without a continuity correction. We treated the primary phenotype-assignment rule and its five alternatives as one family of six tests of the same association. We compared their unadjusted *p* values with a Bonferroni threshold of 0.05/6 (0.0083). We applied Holm’s correction separately within each gene to the six pairwise contrasts in log *ω* between FAS1 domains.

We made no further adjustment for multiple testing. The remaining sensitivity analyses, including both alternative assignments of G623R, assessed the robustness of the primary estimate. We treated the model comparisons and evolutionary screens as exploratory and interpreted their nominal *p* values descriptively.

We reported a sample odds ratio for the FAS1 family comparison of backbone conformation between glycine and other residues. For the two-sided Mann–Whitney tests, we report *U* for the first group (amyloid or glycine). For the variant-level RSA comparison and the FAS1 family comparison of frustration indices, we used the normal approximation with tie and continuity corrections. As a follow-up to the position-level analysis, we compared continuous RSA between deposit classes using an exact permutation test (S1 Text). We reproduced the statistical analyses in Python 3.13.5 using SciPy 1.17.1 and statsmodels 0.15.0.

### Use of large language models

We used Claude Opus 5 (Anthropic) and OpenAI Codex to assist with the development of analysis and plotting scripts and with language editing. We reviewed the final code line by line and checked selected numerical results against independent calculations and original data sources. We verified computational reproducibility by rerunning the offline analysis pipeline from the archived inputs. The authors take full responsibility for the analyses, interpretations and conclusions.

## Supporting information

S1 Text. Supplementary methods, results, figures and tables.

S1 Data. Backbone amide chemical shifts and perturbations at 112 matched TGFBIp positions.

S2 Data. Logistic regression models of deposit class in 44 TGFBI variants.

S3 Data. Weighted additive model of log omega across the four FAS1 domains.

## Data and code availability

The reproduction package accompanying this study (version 1.4.7) contains the analysis scripts, input data, result tables, figure code and documentation of third-party data sources and licences. The DOI for this release is https://doi.org/10.5281/zenodo.25181899. Residue-level chemical shifts and CSPs are provided in S1 Data. S2 Data and S3 Data contain the logistic and weighted regression results, respectively. The isolated-domain assignments are available from the Biological Magnetic Resonance Data Bank under accessions 18466, 18467 and 11311.

## Supporting information captions

**S1 Text. Supplementary methods, results, figures and tables.** The file includes Supplementary Figures S1–S5 and Supplementary Tables S1–S11.

**S1 Data. Backbone amide chemical shifts and perturbations at 112 matched TGFBIp positions.** The last column gives the percentage of the squared chemical-shift perturbation contributed by the weighted ¹⁵N term for the uncentred comparison with BMRB 18466.

**S2 Data. Logistic regression models of deposit class in 44 *TGFBI* variants.** Each row gives one coefficient on the log-odds scale. The 16 models comprise the 11 distinct models underlying Table 1 and five additional models for hydrophobicity and CamSol scores. The RSA-only model appears once. The Wald tests concern individual coefficients. Table 1 compares nested models by likelihood-ratio tests.

**S3 Data. Weighted additive model of log ω across the four FAS1 domains.** The model uses eight estimates, one per gene and domain. The reference levels are *POSTN* and FAS1-1. Each row reports one coefficient under the constant-ratio hypothesis. All rows share a single test of departure from that hypothesis (*Q*, 3 d.f.). The column neg_log10_p_wald gives −log₁₀(*p*) for each coefficient.

