## Supplementary material for "Three copies of one pentapeptide, one disease domain: position distinguishes the copies and burial the deposits in *TGFBI* corneal dystrophy": S1 Text. Supplementary methods, results, figures and tables.


Reference numbers follow the accompanying article.

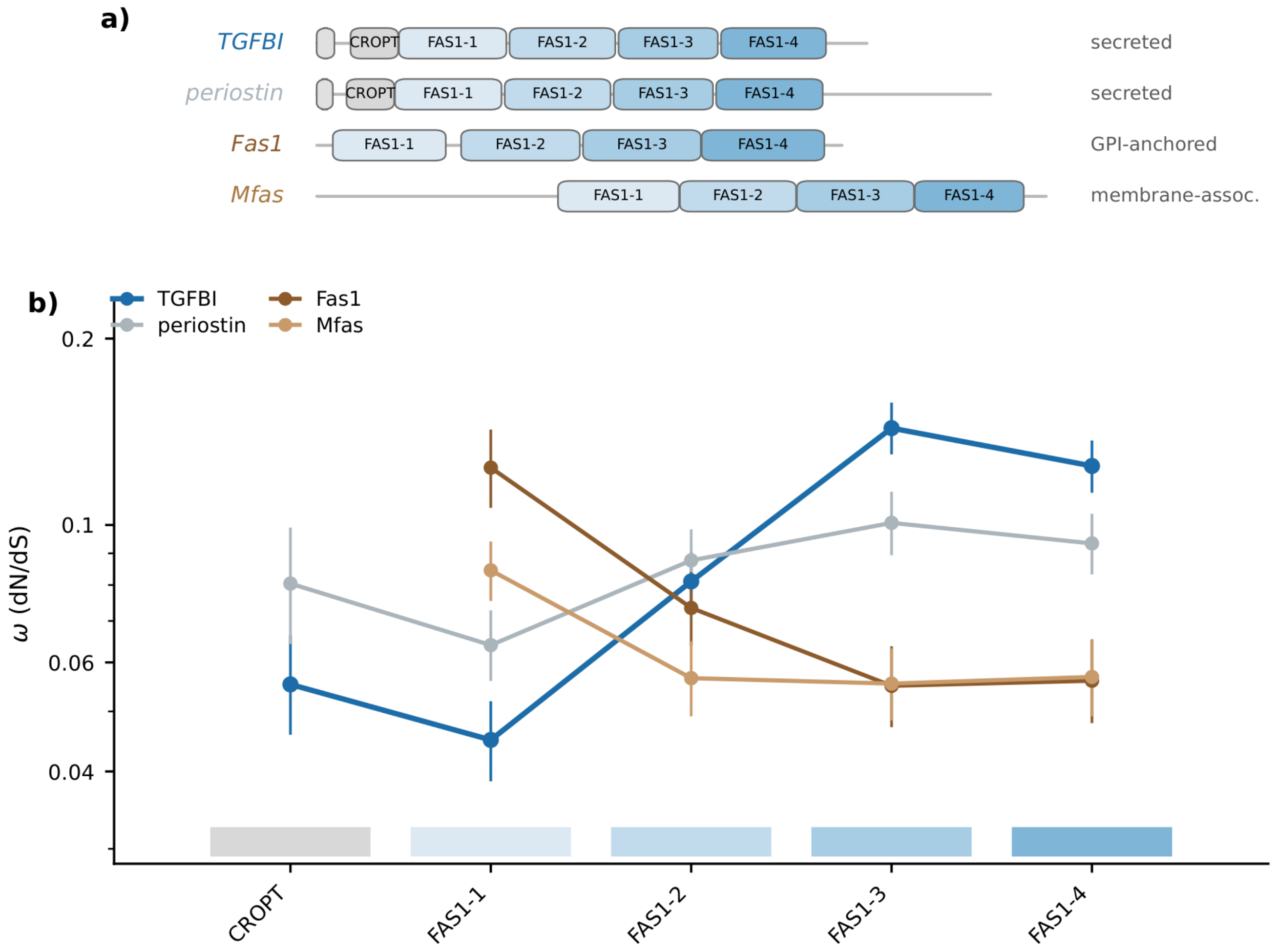



**Supplementary Figure S1. Domain architectures and $\omega$ profiles of four proteins with tandem fasciclin-1 (FAS1) domains.** (a) Domain architectures of transforming growth factor β-induced protein (TGFBIp), periostin, fasciclin-1 (Fas1) and midline fasciclin (Mfas), with mature protein localisation shown at right. The N-terminal cysteine-rich domain (CROPT) is shown for TGFBIp and periostin. (b) Partition-specific $\omega$ ($dN/dS$) estimates with 95% profile-likelihood confidence intervals on a logarithmic scale. The estimates were obtained from 62 matched vertebrate species for *TGFBI* and *POSTN* and from 41 and 42 *Drosophila* species for Fas1 and Mfas, respectively. Taxonomic group and protein localisation covary across these four proteins.

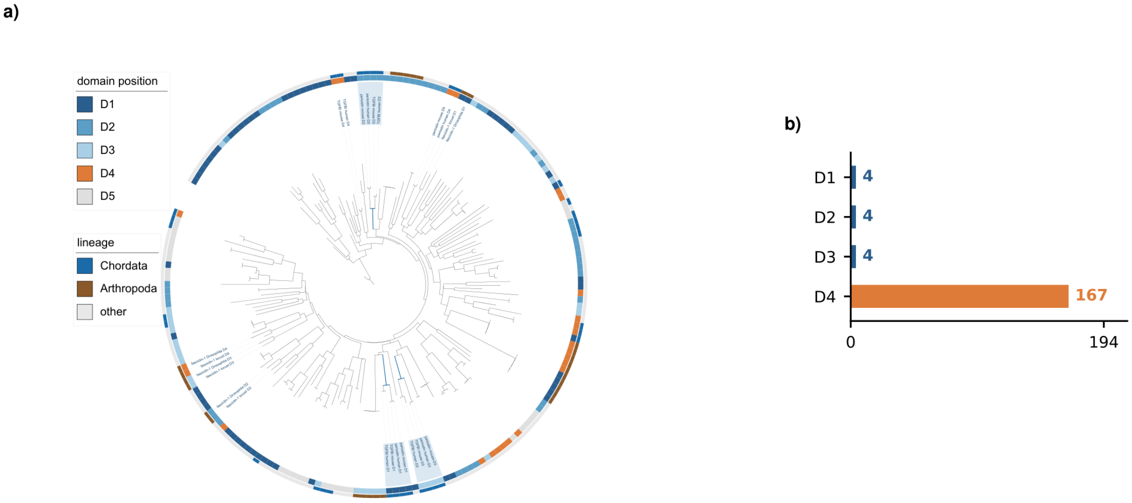


**Supplementary Figure S2. Domain order in the FAS1 phylogeny.** (a) Maximum-likelihood tree of 194 FAS1 domains from nine taxonomic groups. The inner ring shows domain order within each protein (D1–D5), and the outer ring shows taxonomic group. The shaded wedges mark the clades containing only the four corresponding domains from human and mouse TGFBIp and periostin at D1, D2 and D3. Branch support was assessed with the Shimodaira–Hasegawa-like approximate likelihood-ratio test (SH-aLRT) and ultrafast bootstrap (UFBoot). (b) Number of tips in the smallest clade containing the four corresponding domains at each position (D1–D4), using the root chosen to display the tree in (a).

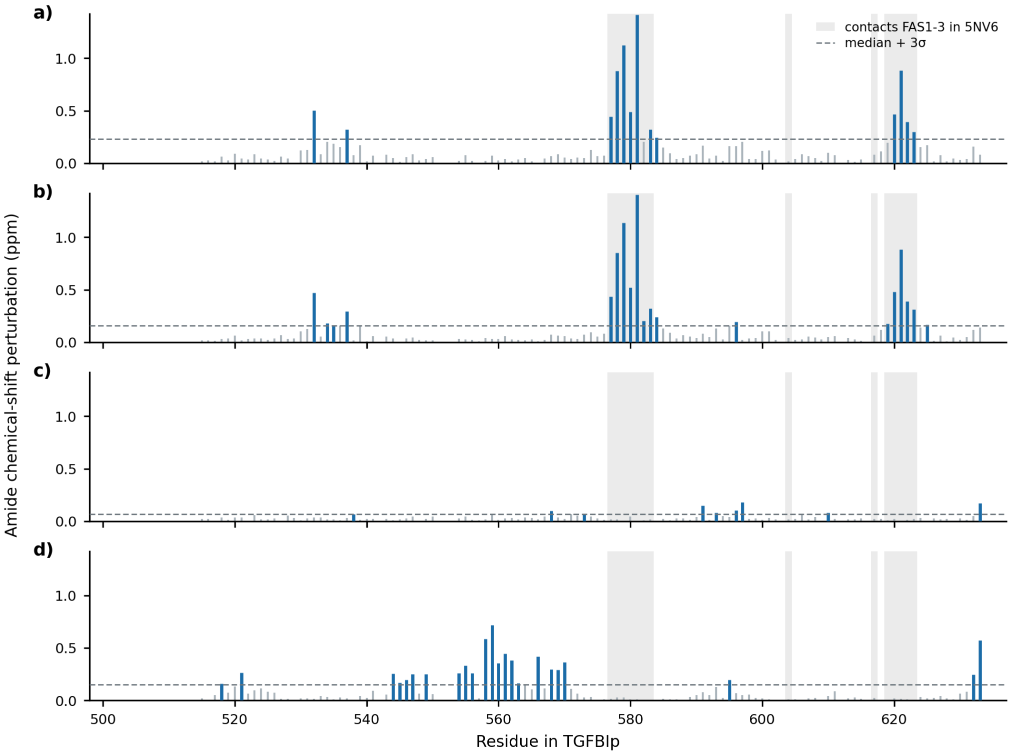


**Supplementary Figure S3. Backbone amide chemical-shift perturbations (CSPs) in FAS1-4.** (a, b) FAS1-3/FAS1-4 tandem versus isolated wild-type FAS1-4, using Biological Magnetic Resonance Data Bank (BMRB) 18466 (a) or 11311 (b) as the isolated-domain reference. (c) Comparison of the two isolated wild-type datasets (BMRB 11311 and 18466). (d) Isolated R555W versus wild-type FAS1-4 (BMRB 18467 and 18466). For panels a and b, we subtracted the median signed shift difference for each nucleus before calculating CSPs. Panels c and d show CSPs calculated from the original differences. All panels use the same scale. Grey shading marks residues contacting FAS1-3 in chain A of 5NV6. Dashed lines indicate the comparison-specific thresholds, and blue bars mark residues above them.

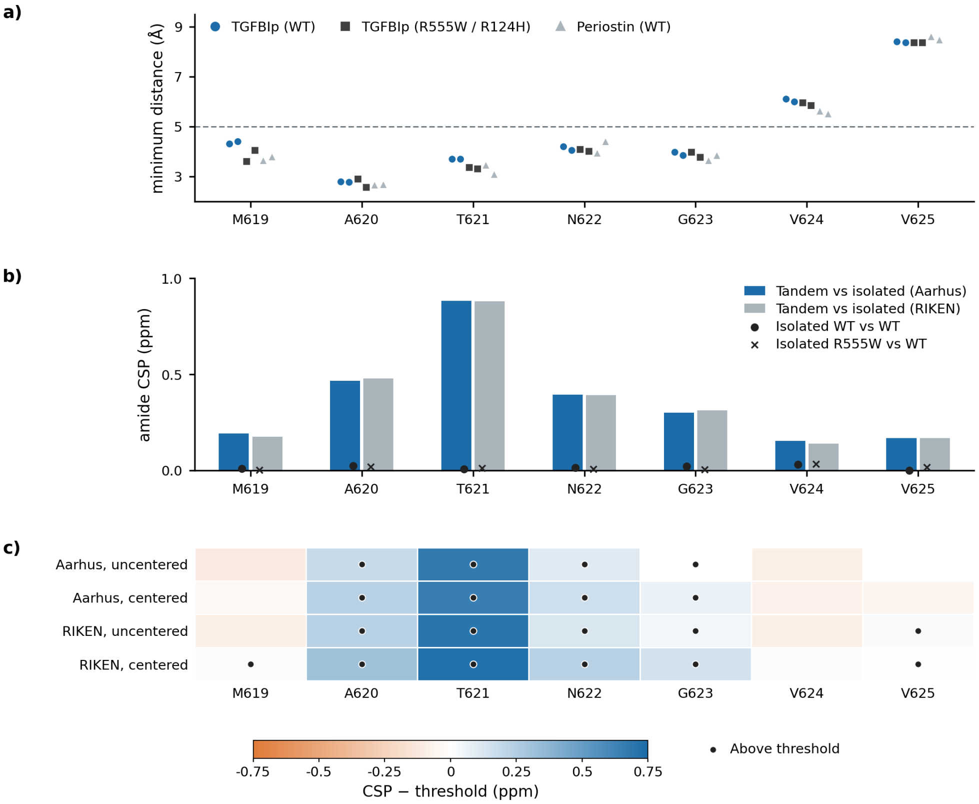



**Supplementary Figure S4. Arg464 proximity and backbone amide chemical-shift perturbations in FAS1-4.** (a) Minimum heavy-atom distances from Arg464 in TGFBIp or Arg458 in periostin. Each column shows six chains. From left to right, the symbols represent wild-type (WT) TGFBIp (Protein Data Bank entry 5NV6, chains A and B), R555W and R124H TGFBIp (7ASG and 7AS7, chain A) and WT periostin (5YJG and 5YJH, chain A). The horizontal axis uses TGFBIp numbering. Periostin residues 615–621 (MTTNGVI) align with TGFBIp residues 619–625 (MATNGVV). The dashed line marks 5 Å. (b) Bars show centred backbone amide chemical-shift perturbations (CSPs) between the WT TGFBIp FAS1-3/FAS1-4 tandem (Kang et al. [21], Table 1) and two isolated WT FAS1-4 references (Aarhus, BMRB 18466 and RIKEN, BMRB 11311). Circles and crosses show uncentred comparisons of isolated WT (RIKEN) and R555W (Aarhus, BMRB 18467), respectively, with isolated WT (Aarhus). (c) Colour shows the CSP minus the threshold for each tandem comparison. Blue indicates values above the threshold and orange indicates values below it. Dots mark all positive differences, including those close to zero. Each row uses its own threshold, the median CSP plus three scaled median absolute deviations (scale factor 1.4826) across the 112 positions assigned in all four datasets.

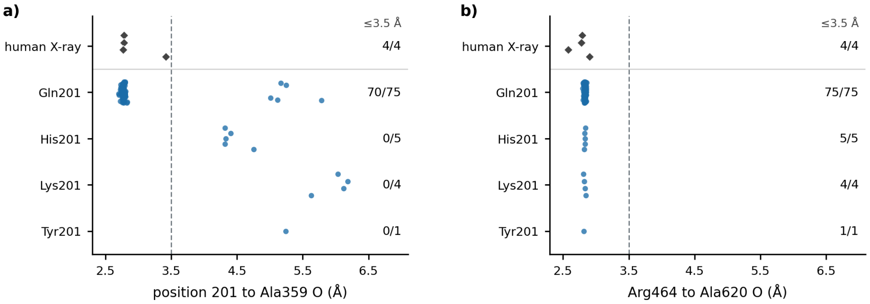



**Supplementary Figure S5. Contacts of the preceding domain with the first alanine of ATNGV.** (a) Distance from the candidate side-chain donor at the position aligned to Gln201 to the carbonyl oxygen of Ala359. (b) Corresponding distance from Arg464 to Ala620. Labels use human TGFBIp numbering. Diamonds mark 5NV6 chains A and B and chain A of 7AS7 and 7ASG. Blue points represent the same 85 AlphaFold models in both panels, grouped by the residue aligned to Gln201. Vertical offsets separate observations. Fractions give the number of distances ≤3.5 Å divided by the number examined. The dashed line marks 3.5 Å.

### Supplementary tables

**Supplementary Table S1. Buried surface area between adjacent FAS1 domains of TGFBIp.** Values are the total solvent-accessible surface area buried across both domains in each pair, reported separately for chains A and B of 5NV6 using the contiguous domain boundaries in Supplementary Table S6. For non-adjacent pairs, the buried area rounded to 0 $Å^2$ in both chains.

| Contact | Chain A, $Å^2$ | Chain B, $Å^2$ |
| --- | --- | --- |
| FAS1-1 / FAS1-2 | 1146 | 1133 |
| FAS1-2 / FAS1-3 | 901 | 919 |
| FAS1-3 / FAS1-4 | 1000 | 1017 |

**Supplementary Table S2. Amino acid identity and $\omega$ estimates for *TGFBI* and *POSTN* across 62 matched species.** For each partition, amino acid identity is the fraction of non-gap residues matching the corresponding human reference at each position, averaged over alignment columns containing a human residue. Separate MG94×REV fits for each gene and partition yielded a single $\omega$ ($dN/dS$) across branches and a 95% profile-likelihood confidence interval.

| Domain | Identity, *TGFBI* | Identity, *POSTN* | $\omega$, *TGFBI* | $\omega$, *POSTN* |
| --- | --- | --- | --- | --- |
| CROPT | 0.940 | 0.873 | 0.0553 (0.0458–0.0664) | 0.0804 (0.0642–0.0990) |
| FAS1-1 | 0.940 | 0.921 | 0.0450 (0.0386–0.0519) | 0.0640 (0.0560–0.0728) |
| FAS1-2 | 0.892 | 0.912 | 0.0811 (0.0725–0.0905) | 0.0877 (0.0777–0.0984) |
| FAS1-3 | 0.855 | 0.910 | 0.1434 (0.1300–0.1576) | 0.1008 (0.0894–0.1132) |
| FAS1-4 | 0.846 | 0.894 | 0.1246 (0.1127–0.1369) | 0.0934 (0.0832–0.1043) |

**Supplementary Table S3. Relative solvent accessibility of four aligned five-residue windows.** Relative solvent accessibility (RSA) was calculated for each window in the computationally excised domain and in the complete parent chain using the same 5NV6 coordinates. Window RSA is the summed solvent-accessible surface area divided by the sum of the residue-specific theoretical maxima. Values are listed in chain A, chain B order. The RSA decrease is the excised-domain RSA minus the parent-chain RSA.

| Copy | Window | Excised-domain RSA | Parent-chain RSA | RSA decrease |
| --- | --- | --- | --- | --- |
| FAS1-1 | 224–228 | 0.170, 0.133 | 0.170, 0.133 | 0.000, 0.000 |
| FAS1-2 | 359–363 | 0.197, 0.191 | 0.125, 0.122 | 0.072, 0.069 |
| FAS1-3 | 486–490 | 0.219, 0.221 | 0.122, 0.111 | 0.097, 0.110 |
| FAS1-4 | 620–624 | 0.137, 0.165 | 0.077, 0.100 | 0.060, 0.065 |

**Supplementary Table S4. Glycine frequency at the FAS1 alignment position corresponding to G623 in human TGFBIp.** Counts and percentages are shown for each of the nine taxonomic groups in the 194-domain alignment used for Supplementary Figure S2.

| Group | Domains | Domains with glycine | Glycine, % |
| --- | --- | --- | --- |
| Archaea | 7 | 7 | 100 |
| Arthropoda | 28 | 16 | 57 |
| Bacteria | 10 | 2 | 20 |
| Chordata | 34 | 33 | 97 |
| Cnidaria | 40 | 35 | 88 |
| Echinodermata | 31 | 29 | 94 |
| Fungi | 14 | 11 | 79 |
| Nematoda | 20 | 18 | 90 |
| Viridiplantae | 10 | 0 | 0 |
| All | 194 | 151 | 77.8 |

**Supplementary Table S5. Glycine, positive $\varphi$ and minimal frustration at the position corresponding to G623.** The analysis included 129 FAS1 domains from Supplementary Table S4 with matched AlphaFold coordinates. For each taxonomic group, the table gives separate counts of domains with glycine, with $\varphi > 0°$, and with a residue classified as minimally frustrated by FrustraEvo [28] at the alignment position corresponding to G623 in human TGFBIp.

| Group | Domains | Glycine | Positive $\varphi$ | Minimally frustrated |
| --- | --- | --- | --- | --- |
| Archaea | 7 | 7 | 7 | 0 |
| Arthropoda | 28 | 16 | 15 | 5 |
| Bacteria | 10 | 2 | 2 | 5 |
| Chordata | 34 | 33 | 28 | 0 |
| Cnidaria | 3 | 3 | 3 | 0 |
| Echinodermata | 12 | 10 | 8 | 1 |
| Fungi | 14 | 11 | 11 | 0 |
| Nematoda | 11 | 9 | 8 | 1 |
| Viridiplantae | 10 | 0 | 0 | 10 |
| All | 129 | 91 | 82 | 22 |

**Supplementary Table S6. FAS1 domain boundaries in human TGFBIp.** The table compares the UniProt annotations (Q15582), the boundaries reported in the full-length structure study [17] and the contiguous spans used for TGFBIp in Table 2 and Supplementary Tables S1 and S3.

| Domain | UniProt | Full-length structure paper [17] | Contiguous spans used here |
| --- | --- | --- | --- |
| FAS1-1 | 103–236 | L103–T238 | 103–239 |
| FAS1-2 | 240–371 | I239–K377 | 240–374 |
| FAS1-3 | 375–498 | T378–P500 | 375–501 |
| FAS1-4 | 502–632 | P501–N637 | 502–635 |

**Supplementary Table S7. Summary of backbone amide chemical-shift comparisons for FAS1-4.** All four comparisons cover the same 112 positions, including 14 residues contacting FAS1-3 in chain A of 5NV6. The table reports median CSPs, thresholds and counts above threshold for contact and noncontact residues. For the tandem comparisons, we calculated CSPs before and after centring the shift differences for each nucleus. Dashes indicate that the two control comparisons used only the original differences.

| Comparison | Median CSP (ppm) | | Cutoff (ppm) | | Contacts above cutoff | | Other residues above cutoff | |
| --- | --- | --- | --- | --- | --- | --- | --- | --- |
| | **Raw** | **Centred** | **Raw** | **Centred** | **Raw** | **Centred** | **Raw** | **Centred** |
| Tandem vs isolated WT (BMRB 18466) | 0.1052 | 0.0668 | 0.2195 | 0.2318 | 11 | 10 | 2 | 3 |
| Tandem vs isolated WT (BMRB 11311) | 0.0957 | 0.0479 | 0.1935 | 0.1607 | 11 | 12 | 5 | 7 |
| Isolated WT vs WT (11311 vs 18466) | 0.0243 | — | 0.0692 | — | 0 | — | 9 | — |
| Isolated R555W vs WT (18467 vs 18466) | 0.0339 | — | 0.1513 | — | 0 | — | 23 | — |

**Supplementary Table S8. Intradomain contacts of asparagine side chains with the backbone.** Each entry gives the partner residue and the heavy-atom distance in Å. OD1 contacts a backbone nitrogen and ND2 contacts backbone carbonyl oxygens. The screen used the deposited orientations and the distance and angle criteria in Methods. The two qualifying ND2 contacts for Asn220 in 5YJH are listed even though its OD1 contact with Val101 fell outside both cutoffs (4.64 Å and 62.3°).

| Structure | Domain | Asn | OD1 to N | ND2 to O |
| --- | --- | --- | --- | --- |
| 5NV6 A | FAS1-1 | 226 | Leu106 (2.82) | Met132 (2.91), Gly134 (2.88) |
| 5NV6 A | FAS1-2 | 361 | Ile243 (2.82) | Leu269 (2.79), Gly271 (3.04) |
| 5NV6 A | FAS1-4 | 622 | Val505 (2.92) | Leu531 (3.04), Arg533 (2.87) |
| 5NV6 B | FAS1-1 | 226 | Leu106 (2.82) | Met132 (2.81), Gly134 (2.88) |
| 5NV6 B | FAS1-2 | 361 | Ile243 (2.81) | Leu269 (2.79), Gly271 (3.04) |
| 5NV6 B | FAS1-4 | 622 | Val505 (2.85) | Leu531 (2.86), Arg533 (3.04) |
| 5YJG A | FAS1-1 | 220 | Val101 (2.84) | Ile126 (2.93), Gly128 (2.97) |
| 5YJG A | FAS1-2 | 355 | Ile237 (2.81) | Leu263 (2.85), Arg265 (3.02) |
| 5YJG A | FAS1-4 | 618 | Leu499 (3.03) | Leu525 (3.31), Gln527 (2.71) |
| 5YJH A | FAS1-1 | 220 | — | Ile126 (2.66), Gly128 (2.61) |
| 5YJH A | FAS1-2 | 355 | Ile237 (2.85) | Leu263 (2.59), Arg265 (3.28) |
| 5YJH A | FAS1-4 | 618 | Leu499 (2.81) | Leu524 (3.42), Leu525 (2.63), Gln527 (3.24) |

**Supplementary Table S9. Solvent-accessible surface area restored by omitting Arg464 atoms beyond Cβ.** For each window, loss is the decrease in solvent-accessible surface area (SASA) upon inclusion of FAS1-3, and gain is the increase in SASA after omission of the Arg464 atoms beyond Cβ. Percentages use unrounded areas. All calculations used fixed 5NV6 coordinates and a 1.4 Å probe.

| Window | Chain | Points per atom | Loss (Å$^2$) | Gain (Å$^2$) | Restored (%) |
| --- | --- | --- | --- | --- | --- |
| 620–624 | A | 100 | 46.24 | 20.63 | 44.6 |
| 620–624 | B | 100 | 50.55 | 25.21 | 49.9 |
| 620–624 | A | 960 | 44.75 | 21.55 | 48.2 |
| 620–624 | B | 960 | 45.66 | 21.13 | 46.3 |
| 615–624 | A | 100 | 159.53 | 21.92 | 13.7 |
| 615–624 | B | 100 | 166.51 | 26.50 | 15.9 |
| 615–624 | A | 960 | 161.72 | 23.16 | 14.3 |
| 615–624 | B | 960 | 160.66 | 22.47 | 14.0 |

**Supplementary Table S10. Sensitivity of tandem chemical-shift perturbations to reference, centring and threshold.** The cutoff is the median CSP plus k times the scaled median absolute deviation ($1.4826 \times \text{MAD}$) across 112 positions. The last column lists residues above the cutoff in M619–V625. All 12 settings share the same tandem assignments. Supplementary Figure S4c uses $k = 3$.

| BMRB | Processing | k | Cutoff (ppm) | Above cutoff (of 112) | Above cutoff in M619–V625 |
| --- | --- | --- | --- | --- | --- |
| 18466 | Raw | 2.5 | 0.20045 | 16 | A620, T621, N622, G623, V625 |
| 18466 | Raw | 3.0 | 0.21950 | 13 | A620, T621, N622, G623 |
| 18466 | Raw | 3.5 | 0.23855 | 12 | A620, T621, N622 |
| 18466 | Centred | 2.5 | 0.20427 | 13 | A620, T621, N622, G623 |
| 18466 | Centred | 3.0 | 0.23177 | 13 | A620, T621, N622, G623 |
| 18466 | Centred | 3.5 | 0.25926 | 12 | A620, T621, N622, G623 |
| 11311 | Raw | 2.5 | 0.17722 | 17 | A620, T621, N622, G623, V625 |
| 11311 | Raw | 3.0 | 0.19353 | 16 | A620, T621, N622, G623, V625 |
| 11311 | Raw | 3.5 | 0.20984 | 15 | A620, T621, N622, G623, V625 |
| 11311 | Centred | 2.5 | 0.14187 | 22 | M619, A620, T621, N622, G623, V625 |
| 11311 | Centred | 3.0 | 0.16067 | 19 | M619, A620, T621, N622, G623, V625 |
| 11311 | Centred | 3.5 | 0.17947 | 16 | A620, T621, N622, G623 |

**Supplementary Table S11. Reported conditions for the four sets of backbone amide assignments.** Sources were Kang et al. [21] and BMRB entries 18466 [46], 11311 [47] and 18467 [48]. The two samples for entries 18466 and 18467 also contained 50 mM arginine and 50 mM glutamate. NaCl concentrations exclude other solutes. WT denotes wild type.

| Dataset | Construct | Buffer | NaCl (mM) | pH | Temp. | Field (MHz) |
| --- | --- | --- | --- | --- | --- | --- |
| Kang et al. | WT tandem | 20 mM Tris-HCl | 100 | 7.3 | 25 °C | 800, 900 |
| 18466 | WT FAS1-4 | 50 mM sodium phosphate | 100 | 7.4 | 300 K | 700, 800 |
| 11311 | WT FAS1-4 | 20 mM d-Tris-HCl | 100 | 7.0 | 296 K | 800 |
| 18467 | R555W FAS1-4 | 50 mM sodium phosphate | 100 | 7.4 | 300 K | 700, 800 |

### Supplementary methods and results

**Sensitivity of the asparagine screen.** We searched for backbone N and O atoms within 5 Å of each asparagine side-chain OD1 and ND2, respectively. We retained the deposited side-chain orientations. For TGFBIp we used the UniProt ranges in Supplementary Table S6. For periostin we assigned the four domains to residues 97–230, 234–365, 368–492 and 496–628 for this screen. In 5YJH, both Asn220 ND2 contacts were within 2.66 Å, but the OD1 criterion was not met. Failure to meet the screen does not establish the absence of a contact in solution.

**Asparagine in the wider FAS1 family.** In the 194-domain alignment, 128 sequences carried asparagine at the position corresponding to Asn622. The 194 domains include repeats from the same proteins and share evolutionary history. We report these counts descriptively.

**Contact geometry and sensitivity to thresholds.** In chain A of 5NV6, M619 was 4.31 Å from Arg464 and V625 was 8.41 Å away. Across the 12 settings in Supplementary Table S10, A620, T621 and N622 exceeded the CSP cutoff in all 12, G623 in 11 and V624 in none. M619 and V625 exceeded the cutoff in two and six settings, respectively. These counts describe sensitivity to analysis choices. The comparisons used the same experimental assignments. With Arg464 as the reference in 5NV6, 7AS7 and 7ASG and Arg458 in 5YJG and 5YJH, the largest minimum heavy-atom distance across the first four motif positions was 4.40 Å and the smallest at the fifth position was 5.51 Å.

**Contributions to squared CSP.** The uncentred differences at T621 were +0.464 and +0.461 ppm for $^{1}H$ and +3.799 and +3.830 ppm for $^{15}N$ with BMRB 18466 and 11311, respectively. In each comparison, T621 ranked second in absolute $^{15}N$ difference and third in absolute $^{1}H$ difference among the 112 positions. The ranks were unchanged after centring. The weighted $^{15}N$ term accounted for 72.8% and 73.4% of squared CSP at T621 and 1.1% and 1.8% at A620 before centring. These percentages depend on the scaling factor used in the CSP calculation. The final column of S1 Data reports the uncentred comparison with BMRB 18466.

**Paired comparison of interdomain contacts.** We mapped positions in the 126-sequence alignment to human TGFBIp. Of 95 sequences with ATNGV in both FAS1-2 and FAS1-4 and no gaps at positions corresponding to 201, 213, 464 and 475, 85 had a sequence-matched AlphaFold Protein Structure Database model (release 6) [44,45] with both pairs resolved and passing the confidence screen. For each pair we required a predicted local distance difference test score ≥90 at the two selected positions in the preceding domain (201 and 213 or 464 and 475) and at all five motif positions. We required predicted aligned error ≤5 Å in both directions between the first selected position and each of the other six sites.

We measured the shortest distance from a candidate side-chain donor to the carbonyl oxygen of the first alanine in each motif. Candidate atoms were Gln NE2, either His ring nitrogen, Lys NZ, Tyr OH and the Arg side-chain nitrogens. The distance was ≤3.5 Å at the Gln201-equivalent site in 70 of 75 models with glutamine and in none of the models with histidine (5), lysine (4) or tyrosine (1). At the Arg464-equivalent site all 85 models met this criterion (Supplementary Figure S5). Sequence identity and predicted geometry are coupled in these models. These observations do not establish the effect of a substitution on the contact in solution.

**C-terminal regions of the two paralogues.** The structures compared in Table 2 span the N-terminal domain and the four FAS1 domains in each protein. Using the annotated FAS1-4 boundaries, the C-terminal region comprises 208 residues in periostin and 51 in TGFBIp. Most of the periostin C-terminal region lies outside the resolved coordinates used in Table 2. In the AlphaFold model, this region has a mean predicted local distance difference test (pLDDT) score of 43.9, compared with 93.4–95.5 for the five domains. All five annotated alternative-sequence segments lie within this region.

**Circular-shift tests of interface overlap.** On the FAS1-4 face, seven footprint residues overlapped the ordered core of the V624M fibril (residues 569–609 [19], $p = 0.137$), and six overlapped the peptide identified by mass spectrometry in corneal amyloid deposits (residues 571–588 [37], $p = 0.099$). On the FAS1-3 face, both R496 and P501 lay within the footprint when the test covered residues 375–501 ($p = 0.039$). Restricting the test to the UniProt span (375–498) left R496 as the only variant site ($p = 0.081$). Across the 127 positions in the longer span, P501 and R496 ranked first and sixth, respectively, by RSA loss upon inclusion of FAS1-4. The two-site comparison was exploratory and motivated by inspection of the structure.

**Phenotype-assignment sensitivity analysis.** For G623D, two entries were classified as amyloid (lattice phenotypes) and two as granular (Reis–Bücklers and epithelial basement membrane phenotypes) [4,50]. The report describing a Salzmann-like phenotype documented Congo red-positive deposits [49] and was unassigned under the phenotype-label rules. G623D was omitted under the majority-report rule because the eligible entries were evenly split.

For L559V, we interpreted “EMBD” in the catalogue [4] as a misspelling of “EBMD” (epithelial basement membrane dystrophy) and assigned the variant to the granular group.

For R124H, we set aside the two entries explicitly labelled as granular corneal dystrophy type 2 (GCD2). The two remaining entries described homozygotes and were labelled “GCD severe type 1” and “GCD severe type 2”. We therefore assigned R124H to the granular group. We repeated the primary analysis 33 times, omitting all variants at one position in each run. The smallest conditional odds ratio was 15.4 after exclusion of the three substitutions at Arg124 (41 variants, two-sided Fisher’s exact test, nominal $p = 0.0061$).

In two additional sensitivity analyses of 45 variants, the conditional odds ratio was 23.9 (exact 95% confidence interval 2.71–1182, nominal $p = 4.3 \times 10^{-4}$) when we assigned G623R to the amyloid group and 11.7 (1.92–131, nominal $p = 0.0031$) when we assigned it to the granular group.

**Position-level sensitivity analysis.** At the RSA cutoff of 0.10, 18 of 26 amyloid-associated positions and one of six granular-associated positions were buried. The two-sided Fisher test sums the probabilities of all tables with the same margins that are no more probable than the observed table. The equal-tailed exact interval is obtained by inverting two one-sided tests. With these conventions, the two-sided $p$ value was 0.029 and the lower limit of the 95% confidence interval was 0.947.

For the sensitivity analysis of continuous RSA, we ranked the 32 positions using unrounded values and assigned average ranks to ties. Assuming exchangeability of deposit labels across positions, we assigned the granular label to each possible set of six positions and the amyloid label to the remaining 26. Positions with tied ranks remained distinct. Of the 906,192 assignments, 2,949 gave a Mann–Whitney $U$ at least as far from its null expectation of 78 as the observed value of 20 (two-sided nominal $p = 0.0033$). The normal approximation with tie and continuity corrections gave $p = 0.0054$ for the same ranks.

**Domain contrasts within each paralogue.** We compared $\log \omega$ between all six pairs of FAS1 domains within each gene using two-sided $z$ tests and adjusted the $p$ values separately for each gene using Holm’s method. The FAS1-1 versus FAS1-3 contrast had the largest absolute $z$ statistic in both genes ($z = -12.83$ for *TGFBI* and $-5.05$ for *POSTN*, with adjusted $p$ values of $7.0 \times 10^{-37}$ and $2.7 \times 10^{-6}$, respectively). For FAS1-2 versus FAS1-4, $z = -5.71$ for *TGFBI* (adjusted $p = 2.3 \times 10^{-8}$) and $z = -0.76$ for *POSTN* (adjusted $p = 0.72$).

**Per-site rates under a matched occupancy filter.** Before occupancy filtering, fixed effects likelihood (FEL) classified 118 of 134 FAS1-1 codons in *TGFBI* and 111 of 156 in *POSTN* as under purifying selection (odds ratio 2.99, Fisher’s exact $p = 4.75 \times 10^{-4}$). Of the 156 *POSTN* columns, 23 had occupancy below 50%. At a minimum occupancy of 50%, the counts were 118 of 134 and 111 of 133, respectively (odds ratio 1.46, $p = 0.30$). At the 80% threshold, the counts were 118 of 133 and 111 of 133, respectively, giving an odds ratio of 1.56 ($p = 0.29$). Across the five partitions and both occupancy thresholds, nominal $p$ values ranged from 0.204 to 1.00.

**Coverage and controls for the frustration analysis.** AlphaFold coordinates were available for 129 of the 194 domains. Coverage was lowest in Cnidaria (3 of 40 domains), followed by Echinodermata (12 of 31) and Nematoda (11 of 20). All domains in the other six groups had model coordinates. In each of the three groups with incomplete coverage, glycine was the majority residue at the position corresponding to G623 in both the full and modelled sets (Supplementary Tables S4 and S5).

We tested sensitivity to the alignment and the source of the coordinates using the 16 FAS1 domains from the four tandem proteins. Rebuilding the alignment with FrustraEvo changed the consensus frustration state at 6 of 134 reference positions. At all six positions, the absolute frustration information content was below 0.33 in both runs. Replacing the AlphaFold coordinates for the four human TGFBIp domains with those from 5NV6 chain A changed the consensus state at 2 of 134 positions. At the position corresponding to G623, all three runs gave a neutral consensus state and an information content of 0.934.
